# Comprehensive Performance Evaluation of Emerging Long-Read Sequencing Technologies

**DOI:** 10.64898/2026.12.11.773206

**Authors:** Yingqi Wang, Shuqi Cao, Hao Wang, Xin Li, Tao Jiang

## Abstract

**Background:** How CycloneSEQ compares with established long-read sequencing platforms across variant classes and sequencing depths remains poorly characterized. Using the human reference sample HG002, we benchmarked CycloneSEQ against Oxford Nanopore Technologies (ONT) and Pacific Bioscience (PacBio) HiFi across read characteristics, genome alignment, variant detection, and haplotype phasing.

**Results:** The three platforms showed broadly similar genome coverage and performance in detecting single-nucleotide variants. At 30×, median F1 scores for structural variant detection in the Challenging Medically Relevant Genes benchmark were 0.838 for CycloneSEQ, 0.840 for ONT, and 0.835 for HiFi. In the refined whole-genome analysis, ONT achieved the highest structural variant F1 scores and also produced the longest reads overall. HiFi had the highest read-level accuracy and performed best in detecting small insertions and deletions. With LongPhase, raw phase-block N50 was highest for CycloneSEQ (2.124 Mb), followed by ONT (1.335 Mb) and HiFi (0.535 Mb), whereas HiFi achieved the highest phasing accuracy. Gains from additional sequencing depth began to diminish at intermediate depths, and depth requirements varied by variant class. Parameter tuning yielded modest improvements that varied among callers.

**Conclusions:** On HG002, CycloneSEQ generated long phase blocks and detected structural variants in challenging genes with F1 scores close to those of established platforms. Our reusable benchmarking framework can guide platform and sequencing depth selection for specific variant detection and phasing tasks.

## 1. Introduction

Precision medicine relies on accurate identification and interpretation of genomic variants in individual genomes. Short-read sequencing has been widely used in population genomics and clinical testing, but it remains limited in repetitive sequences, complex structural variants, and long-range haplotypes[1]. Long-read sequencing provides contiguous information across extended genomic regions and has expanded the analysis of structural variants, complex genomic regions, and haplotypes. These capabilities now support genetic disease research, pharmacogenomics, and reference genome construction[2–4]. What remains less clear is how well emerging long-read platforms support these analyses when data are processed under comparable conditions. Evaluating emerging platforms therefore requires first understanding how established platforms differ and how much of that difference is shaped by downstream analytical tools.

Human long-read sequencing studies have relied mainly on Pacific Bioscience (PacBio) HiFi and Oxford Nanopore Technologies (ONT) data. HiFi sequencing generates accurate consensus reads through multiple passes over circular DNA templates[5], whereas ONT detects changes in ionic current as DNA molecules pass through nanopores[6]. Both platforms have been used in telomere-to-telomere (T2T) reference genome construction, human pangenome research, and the study of complex structural variants[4,7,8]. They differ, however, in read-length distributions, per-read accuracy, error profiles, and compatibility with downstream tools, and these differences can affect performance in a task-dependent manner. This makes it difficult to separate platform effects from tool effects when evaluating a new sequencing technology.

Several new long-read platforms have recently become available, including AXP100, PolyseqOne, Gseq-500, and CycloneSEQ G400-ER. Here, we focused on CycloneSEQ[9], which is a commercially available, supports large-scale sequencing, and shares the nanopore ionic-current sensing principle with ONT while differing in its pore system, chip architecture, library preparation workflow, and basecalling algorithms. Most existing variant-calling and phasing tools, however, were developed mainly for ONT or HiFi data. Benchmarking a new platform can therefore be affected by data characteristics, tool compatibility, sequencing depth, and the choice of benchmarking dataset. Without controlling these factors, it is hard to know whether a performance difference reflects the platform itself or the analytical workflow around it.

We therefore compared CycloneSEQ, ONT, and HiFi using HG002 as a common reference sample within a unified analytical framework. Sequencing depths, reference genomes, and alignment strategies were matched as closely as possible to reduce differences caused by analytical conditions. We evaluated read and alignment characteristics; small and structural variants; medically relevant regions, including Challenging Medically Relevant Genes (CMRG), short tandem repeats (STRs), and mobile element insertions (MEIs); low-frequency candidate variants; and haplotype phasing. We also generated a CycloneSEQ-specific depth series from 5× to 90× and tested SV caller parameter settings to examine how depth and computational choices affect its performance. Our aim was to determine where CycloneSEQ performs comparably to established platforms, where it does not, and how sequencing depth and analysis settings change these conclusions. The resulting framework should also be useful for evaluating other emerging long-read technologies.

## 2. Results

### 2.1 Sequencing Principles and a Unified Benchmarking Framework

We first summarize the sequencing principles underlying the three long-read platforms (Fig. 1a). HiFi generates high-accuracy reads by performing multiple sequencing passes over the same circular DNA molecule and producing a consensus sequence. Both ONT and CycloneSEQ rely on changes in ionic current generated as single-stranded DNA passes through nanopores, with basecalling models converting continuous electrical signals into nucleotide sequences. Although ONT and CycloneSEQ share a nanopore-based sequencing principle, they differ in their nanopore and motor protein systems, sensor and signal acquisition architectures, library preparation chemistries, and basecalling models. These platform-specific characteristics may further influence read alignment, variant detection, and haplotype phasing.

**Figure 1.**
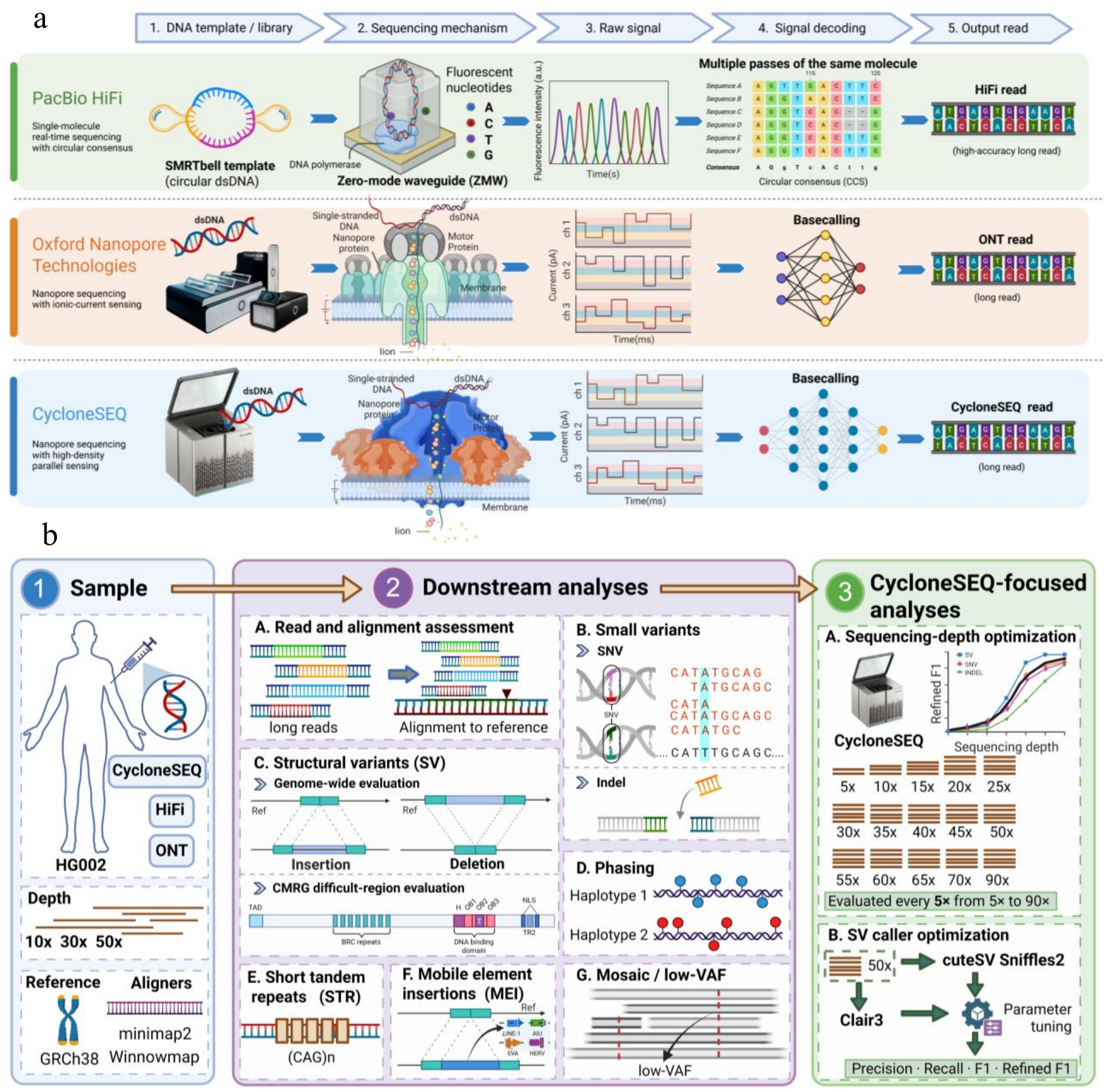
Read generation and study design for the cross-platform benchmark. (a) PacBio HiFi uses repeated observations of a circular SMRTbell template to generate a circular consensus read. ONT and CycloneSEQ infer DNA sequence from changes in ionic current during nanopore translocation. (b) The benchmark uses HG002 from all three platforms at 10×, 30× and 50×, with GRCh38 as the primary reference. The analyses cover read and alignment characteristics, small variants, SVs in genome-wide and CMRG benchmark regions, phasing, STRs, MEIs and low-VAF mosaic SV candidates. CycloneSEQ-specific analyses use 5× through 70× in 5× increments plus 90×, and test selected cuteSV and Sniffles2 settings. Alt text: Diagram contrasting circular consensus sequencing with nanopore signal-based sequencing, followed by the HG002 benchmark design. Three long-read datasets are compared across matched depths and two aligners for read properties, variant detection and haplotype phasing. Additional CycloneSEQ analyses vary sequencing depth and structural-variant caller settings.

Based on these technological differences, we established a unified cross-platform benchmarking framework (Fig. 1b). Using HG002 as a common reference sample, we systematically compared CycloneSEQ, ONT, and HiFi in terms of read and alignment characteristics, detection of different variant types, analysis of challenging genomic regions, and haplotype phasing under consistent sampling, reference genome, and alignment strategies. For CycloneSEQ, we additionally performed SV caller parameter optimization and sequencing-depth gradient analyses spanning 5×–90× to distinguish the contributions of platform characteristics, algorithmic compatibility, and sequencing depth to detection performance, and to explore suitable analytical parameters and sequencing depths for this platform.

### 2.2 Baseline Sequencing Characteristics

To minimize depth-related effects, we compared read characteristics, GRCh38 alignment concordance, and reference coverage using the 30× downsampled datasets (Fig. 2a–g). ONT achieved the longest mean read length and read N50 (18.42 and 29.40 kb, respectively), followed by CycloneSEQ (16.19 and 25.95 kb) and HiFi (14.02 and 16.77 kb). Compared with HiFi, CycloneSEQ had a 15.5% greater mean read length and an approximately 1.55-fold higher read N50 (Fig. 2a, Supplementary Table 1).

**Figure 2.**
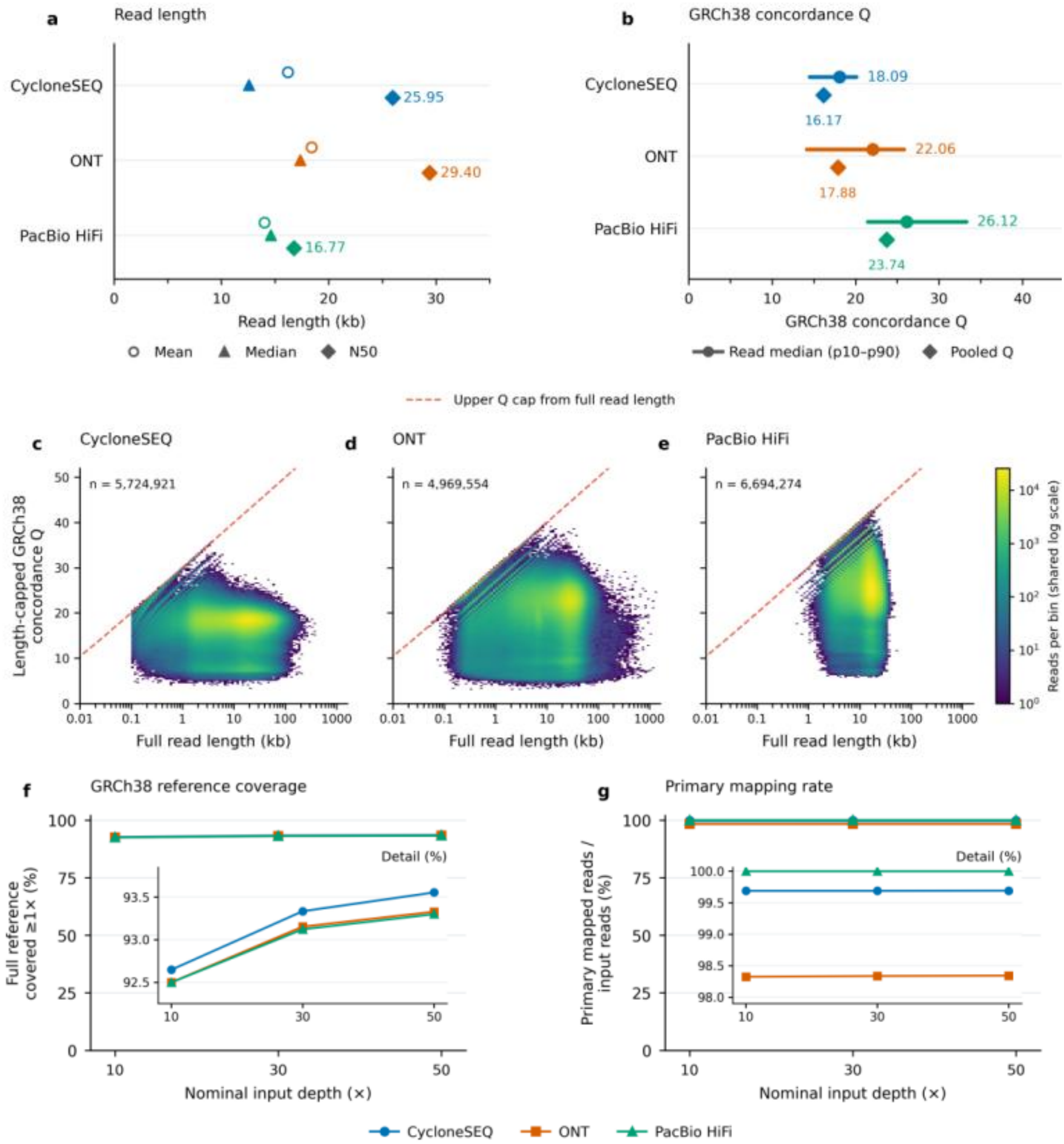
Read characteristics, GRCh38 alignment concordance and reference coverage. (a) Mean read length (open circles), median read length (triangles) and N50 (diamonds) at 30×. (b) Median read-level alignment concordance Q (circles), 10th–90th percentiles (lines) and pooled concordance Q (diamonds). (c–e) Full read length and length-capped alignment concordance Q for CycloneSEQ, ONT and HiFi. The panels share binning and a logarithmic density scale. Dashed lines denote the theoretical Q ceiling based on full read length. Concordance Q includes true HG002–GRCh38 differences. (f) Breadth at ≥1× across the full GRCh38 reference, including ambiguous bases and auxiliary sequences in the denominator. (g) Fraction of input reads with a primary alignment. Panels f and g use minimap2. Insets show enlarged views. Alt text: Read-length summaries, alignment-concordance distributions, reference coverage and primary mapping rates for three HG002 datasets. Coverage breadth increases with depth. Concordance includes genuine sample-to-reference differences as well as sequencing and alignment errors.

For GRCh38 alignment concordance, HiFi achieved the highest overall concordance Q (23.74), followed by ONT (17.88) and CycloneSEQ (16.17). Median per-read concordance Q values were 26.12, 22.06, and 18.09, respectively (Fig. 2b, Supplementary Table 2). Joint read-length and concordance-Q distributions showed that HiFi reads were concentrated in higher-concordance regions, whereas ONT exhibited a broader quality distribution. CycloneSEQ maintained a continuous distribution across a relatively broad range of read lengths (Fig. 2c–e; Supplementary Table 4). Additional analyses assessed alignment sensitivity using Winnowmap and reference coverage against the HG002 v1.2 diploid assembly (Supplementary Fig. S1a–d; Supplementary Table 25).

At 30×, CycloneSEQ achieved the highest GRCh38 ≥1× coverage (93.33%), exceeding ONT (93.15%) and HiFi (93.12%) by 0.18 and 0.21 percentage points, respectively (Fig. 2f). Coverage increased with sequencing depth and began to stabilize beyond 30×, reaching 93.55% for CycloneSEQ at 50×. HiFi had the highest primary alignment rate (99.997%), while CycloneSEQ reached 99.69%, 0.31 percentage points lower than HiFi but 1.35 points higher than ONT (98.34%) (Fig. 2f–g; Supplementary Table 3). Overall, CycloneSEQ combined relatively long reads with high reference coverage and primary alignment rates, providing a favorable basis for downstream variant detection and haplotype analysis.

### 2.3 Small- and Structural-Variant Detection across Sequencing Depths and Genomic Regions

We compared small-variant detection at 10×, 30×, and 50× using Clair3 against the Genome in a Bottle (GIAB) HG002 v5.0q small-variant benchmark[10] (Fig. 3a–f; Supplementary Table 5), and evaluated SV detection with cuteSV, Sniffles2, sawfish, and SVDSS against the GIAB HG002 v5.0q whole-genome SV benchmark and the CMRG benchmark[11] (Fig. 3g–l; Supplementary Fig. S2; Supplementary Tables 6–9 and 26). SNV and INDEL performance generally improved with depth, although the magnitude of improvement varied by variant type and platform.

**Figure 3.**
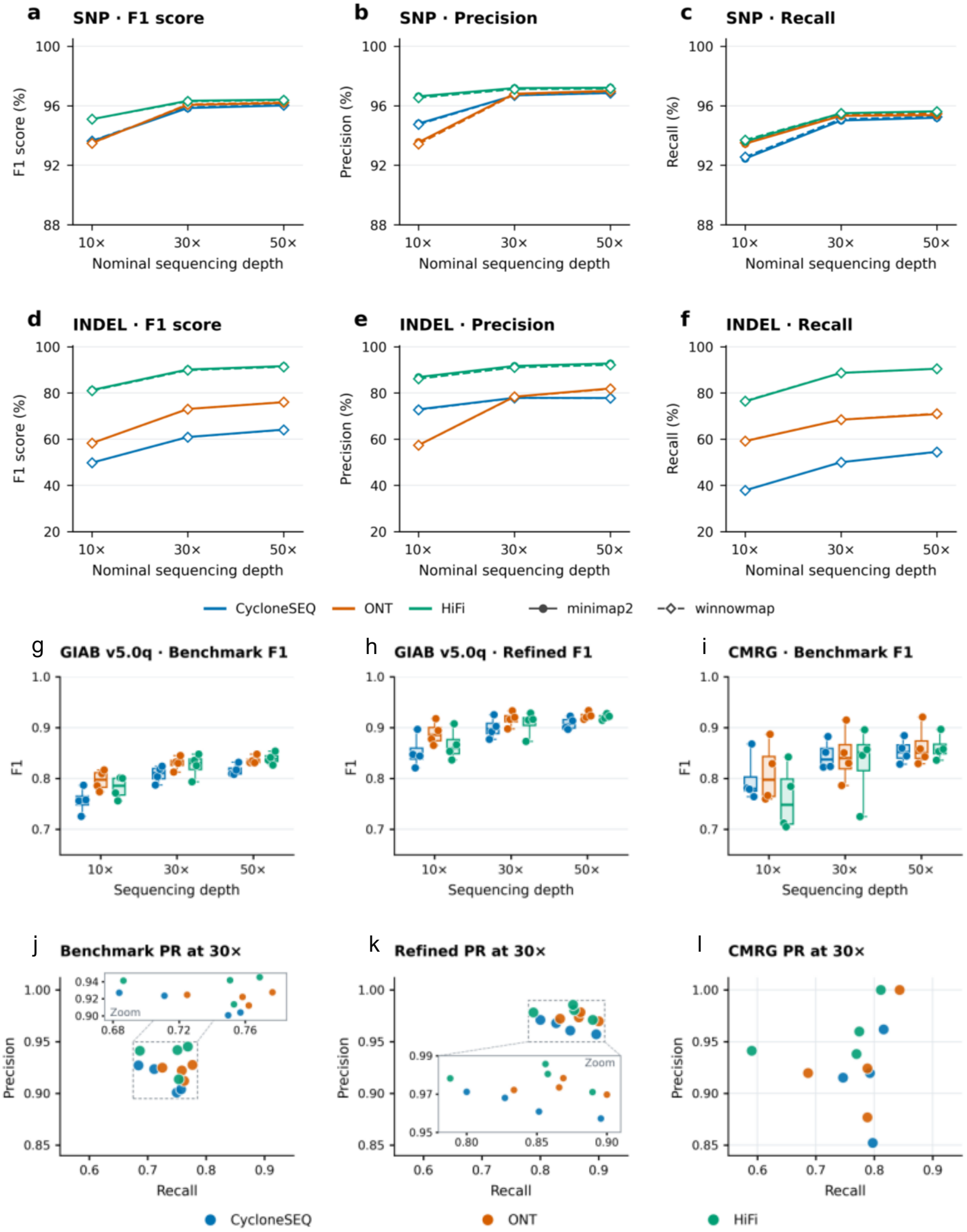
Small- and structural-variant detection performance across sequencing depths and genomic regions. Using HG002 and GRCh38, CycloneSEQ, ONT, and HiFi were evaluated at 10×, 30×, and 50× sequencing depths. (a–c) F1 score, precision, and recall for single-nucleotide variants (SNVs) using Clair3. (d–f) Corresponding metrics for insertions and deletions (INDELs). Solid lines with filled circles indicate minimap2, whereas dashed lines with open diamonds indicate Winnowmap. (g–i) GIAB v5.0q benchmark F1 (g), GIAB v5.0q refined F1 (h), and challenging medically relevant genes (CMRG) benchmark F1 (i) for structural variants (SVs) detected using cuteSV, Sniffles2, sawfish, and SVDSS with minimap2. Boxes represent interquartile ranges, horizontal lines indicate medians, whiskers extend to minimum and maximum values, and points represent individual callers. (j–l) Corresponding precision–recall distributions at 30×, with 12 platform–caller combinations per panel. Insets in j and k show enlarged regions. Refined F1 reflects evaluation after variant representation refinement. Blue, vermilion, and bluish green denote CycloneSEQ, ONT, and HiFi, respectively. Alt text: Multi-panel comparison of small- and structural-variant detection across three long-read platforms. SNV detection performance is similar among platforms, whereas HiFi achieves higher INDEL accuracy. Structural-variant F1 generally improves with sequencing depth and representation refinement, with relative performance varying across platforms, callers, and benchmark regions.

For SNVs, the largest gains occurred between 10× and 30×, with performance stabilizing thereafter. At 30× using minimap2, HiFi achieved the highest F1 (96.33%), followed by ONT (96.06%) and CycloneSEQ (95.84%); all differences were below 0.5 percentage points (Fig. 3a). INDEL detection showed larger platform differences. At 50×, HiFi achieved an F1 of 91.61%, exceeding ONT (75.98%) and CycloneSEQ (64.12%) by 15.63 and 27.49 points. ONT exceeded CycloneSEQ by 11.86 points. CycloneSEQ precision was 77.82%, but recall was 54.52%, 16.32 points below ONT and 35.96 points below HiFi (Fig. 3d–f). Additionally, the recall deficit was the main limitation of CycloneSEQ INDEL performance. Trends were consistent between minimap2 and Winnowmap, indicating that aligner choice alone did not explain the platform differences (Fig. 3a–f, Supplementary Table 5).

In the GIAB v5.0q whole-genome benchmark, raw benchmark F1 scores increased with sequencing depth across all three platforms (Fig. 3g). Based on minimap2 alignments, the median F1 score for CycloneSEQ increased from 0.757 at 10× to 0.811 at 30× and 0.813 at 50×, indicating that most of its detection gains occurred between 10× and 30×. Following variant representation normalization, refined F1 scores increased substantially across all three platforms (Fig. 3h). ONT achieved the highest refined F1 scores at both 30× and 50×, reaching 0.919 and 0.922, respectively. HiFi achieved corresponding scores of 0.916 and 0.921, whereas CycloneSEQ reached 0.898 and 0.907. The gap between CycloneSEQ and ONT narrowed from 2.1 percentage points at 30× to 1.5 percentage points at 50×. Similarly, the difference between CycloneSEQ and HiFi decreased from 1.8 to 1.4 percentage points. The 30× precision–recall distributions further showed that variant representation normalization generally improved precision and recall across platforms, although differences among platforms remained (Fig. 3j,k).

In the challenging CMRG regions, CycloneSEQ demonstrated competitive detection performance, particularly in terms of low-depth F1 and recall (Fig. 3i,l). At 10×, CycloneSEQ F1 exceeded HiFi for three of four callers, with a median paired difference of 4.74 percentage points. At 30× and 50×, CycloneSEQ median F1 was 0.838 and 0.852, close to ONT (0.840 and 0.851). At 30×, CycloneSEQ recall exceeded HiFi for all four callers, with a median paired advantage of 2.30 points, and exceeded ONT for three callers. This sensitivity advantage was accompanied by lower precision in some comparisons, particularly relative to HiFi. Overall, ONT and HiFi retained higher refined whole-genome F1, whereas CycloneSEQ showed competitive CMRG performance and higher sensitivity than HiFi under several low-depth or caller-specific conditions.

### 2.4 Repeat-Associated Variation and Mosaic Variant Detection

At 30×, we compared STR, MEI, and mosaic SV candidate calls (Fig. 4a; Supplementary Table 10). With minimap2 and TRGT, all platforms had similar STR callability across 171,146 catalog loci (99.7%–99.8%). Using the HiFi 30× call set as the reference, ONT achieved 85.4% exact STR-length concordance, compared with 63.0% for CycloneSEQ. Allowing a difference of up to 5 bp increased concordance to 99.4% and 98.6%, respectively, narrowing the gap to 0.8 percentage points (Fig. 4a).

**Figure 4.**
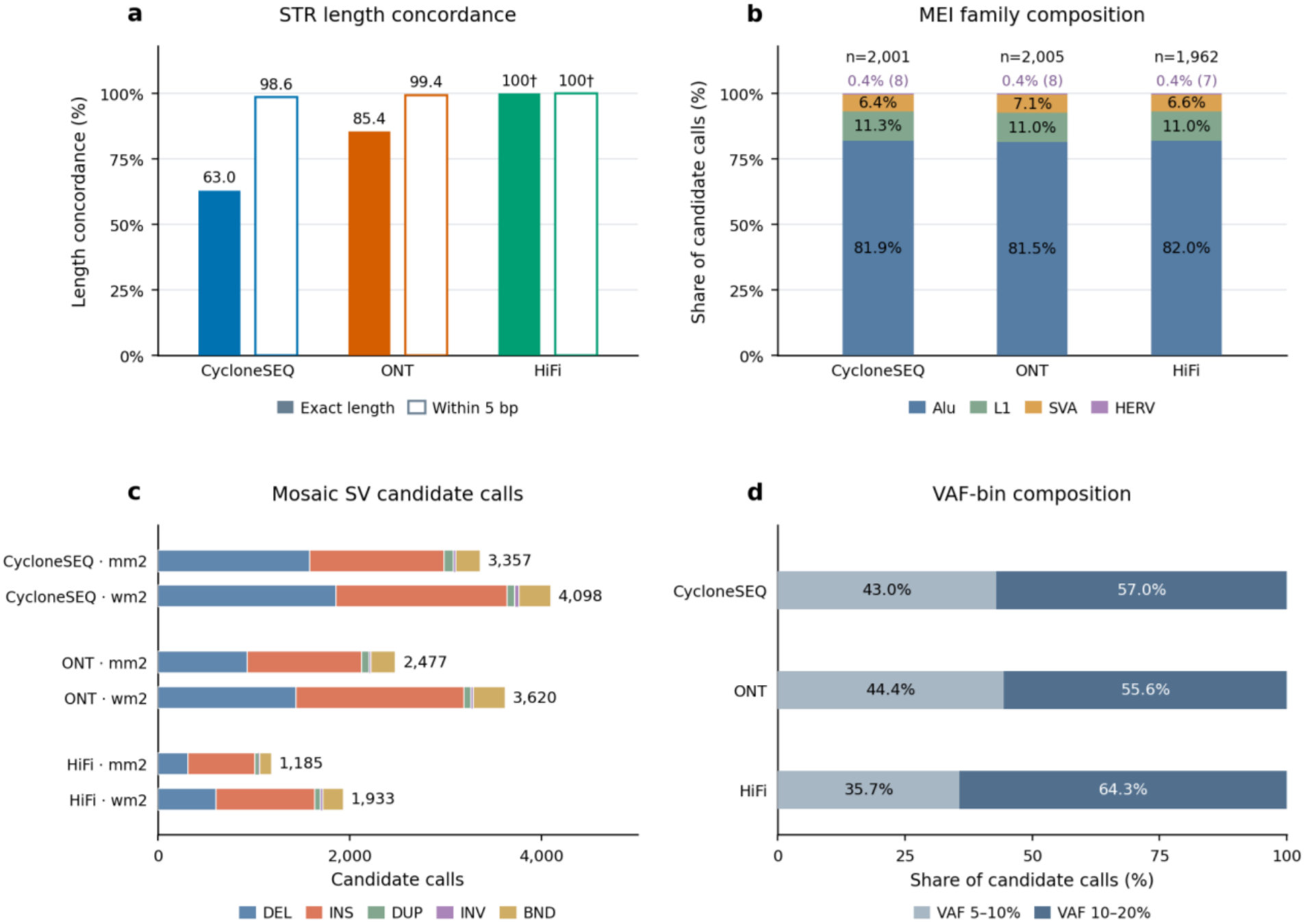
Tandem repeat concordance and candidate mobile element and mosaic calls at 30×. Panels a, b and d use minimap2. (a) STR allele-length agreement with the HiFi call set. Filled bars show exact agreement and outlined bars show agreement within 5 bp, including exact matches. The dagger indicates the HiFi self-comparison. (b) Family composition and total counts for xTEA-long MEI candidates. HERV counts and proportions are annotated. (c) Sniffles2 mosaic-mode candidate counts by SV type and aligner. DEL, deletion. INS, insertion. DUP, duplication. INV, inversion. BND, breakend. mm2, minimap2. wm2, Winnowmap. (d) Candidate proportions in the plotted VAF intervals of 5–10% and 10–20%. Alt text: Panels compare tandem-repeat length agreement with HiFi, mobile-element insertion family counts, and low-frequency structural-variant candidates. Alu insertions dominate the mobile-element candidates. Mosaic-mode candidate yields vary by dataset and aligner.

MEI candidate numbers and family composition were similar across platforms (Fig. 4b; Supplementary Table 11). ONT yielded 2,005 candidates, CycloneSEQ 2,001, and HiFi 1,962, a maximum difference of 43. Alu predominated (81.9%, 81.5%, and 82.0%, respectively); L1 accounted for 11.0%–11.3%, SVA for 6.4%–7.1%, and HERV for approximately 0.4%.

Mosaic SV candidate counts depended more strongly on platform and aligner. With minimap2, CycloneSEQ, ONT, and HiFi yielded 3,357, 2,477, and 1,185 candidates. With Winnowmap, counts increased to 4,098, 3,620, and 1,933, respectively, with CycloneSEQ remaining highest (Fig. 4c; Supplementary Table 12). Candidates with VAF 5%–10% represented 43.0% of CycloneSEQ calls, 44.4% of ONT calls, and 35.7% of HiFi calls. HiFi had the largest proportion in the 10%–20% VAF range (64.3%), compared with 57.0% for CycloneSEQ and 55.6% for ONT (Fig. 4d; Supplementary Table 13).

Overall, CycloneSEQ showed high STR callability, comparable MEI profiles, and the largest mosaic SV candidate counts under both aligners. These findings highlight its potential as a complementary platform for investigating repeat-associated and low-frequency genomic variation.

### 2.5 Haplotype Phasing Continuity and Tool-Dependent Accuracy

We evaluated SNP phasing with LongPhase and WhatsHap using a unified Clair3 call set and 1,905,464 autosomal biallelic heterozygous SNPs shared by the truth set and all 18 conditions within the GIAB v5.0q benchmark regions (Fig. 5; Supplementary Fig. S3; Supplementary Tables 14–15). To assess block continuity from orientation accuracy, raw phase-block N50 was compared with N50 recalculated after splitting blocks at the midpoints of switch-error intervals reported by WhatsHap compare.

**Figure 5.**
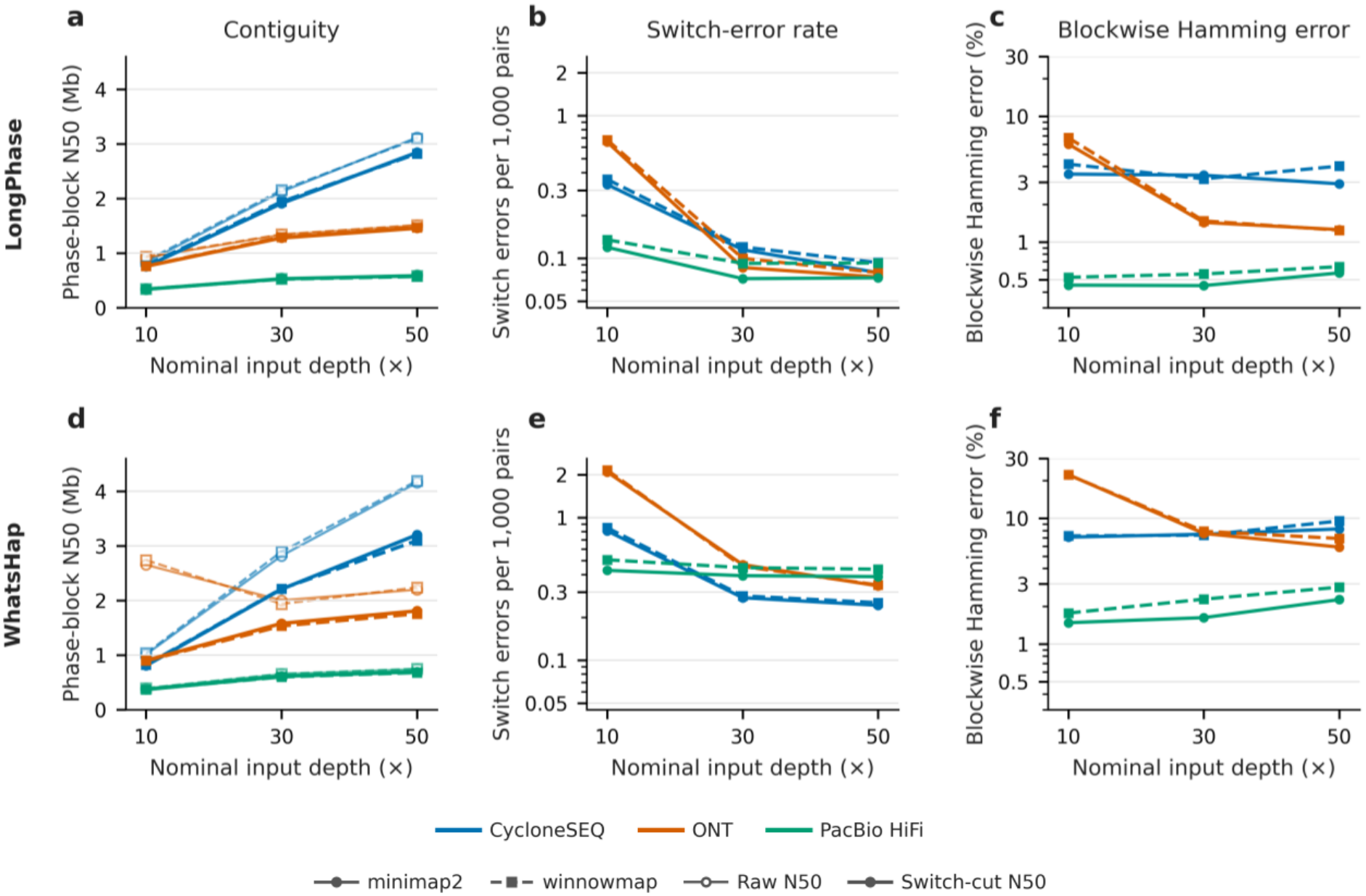
Haplotype phasing contiguity and accuracy across long-read datasets. (a–c) LongPhase phase-block N50, switch errors per 1,000 assessed pairs and blockwise Hamming error at 10×, 30× and 50×. (d–f) Corresponding WhatsHap results. Raw N50 uses block spans after restriction to common markers. Switch-cut corrected N50 splits these blocks at the midpoints of switch-error intervals reported by WhatsHap compare. Colors distinguish platforms; solid circles and dashed squares identify minimap2 and Winnowmap. In the N50 panels, open markers denote raw N50 and filled markers denote corrected N50. Alt text: Six panels compare raw and switch-cut corrected phase-block N50, switch errors and blockwise Hamming errors for LongPhase and WhatsHap. The evaluation uses 1,905,464 shared SNP candidates. CycloneSEQ supports long blocks at intermediate and high depths; HiFi has lower Hamming error, while switch-error ordering depends on the phaser.

CycloneSEQ demonstrated relatively high phase-block continuity at intermediate and high sequencing depths. With minimap2 and LongPhase, its raw phase-block N50 increased from 0.829 Mb at 10× to 2.124 Mb at 30× and 3.117 Mb at 50× (Fig. 5a). At 30×, this was 0.788 Mb higher than ONT (1.335 Mb) and approximately 3.97-fold the HiFi value (0.535 Mb). After switch-error correction, the corresponding N50 values were 1.910, 1.278, and 0.529 Mb for CycloneSEQ, ONT, and HiFi, respectively, indicating that CycloneSEQ maintained the highest corrected phase-block continuity. WhatsHap showed a similar advantage for CycloneSEQ at 30× and 50× (Fig. 5d; Supplementary Fig. S3).

Alongside phase-block continuity, marker coverage and phasing accuracy represent complementary dimensions of haplotype phasing performance. At 30× with minimap2 and LongPhase, the common-marker phasing proportions were 99.75% for HiFi, 99.66% for ONT, and 99.48% for CycloneSEQ. The corresponding switch-error rates were 7.19 × 10⁻⁵, 8.60 × 10⁻⁵, and 1.15 × 10⁻⁴, while blockwise Hamming error rates were 0.45%, 1.43%, and 3.40%, respectively (Fig. 5b,c). HiFi therefore achieved the lowest blockwise Hamming error. Notably, switch-error rankings varied with the phasing tool. With WhatsHap under the same conditions, CycloneSEQ achieved a lower switch-error rate (2.74 × 10⁻⁴) than HiFi (3.91 × 10⁻⁴) and ONT (4.68 × 10⁻⁴), whereas HiFi retained the lowest blockwise Hamming error (Fig. 5e,f).

For SV co-phasing, LongPhase successfully phased 71.51% of eligible heterozygous SVs using the 30× CycloneSEQ reads aligned with minimap2, compared with 68.92% for ONT and 76.48% for HiFi (Supplementary Fig. S3c; Supplementary Table 16). This metric reflects the proportion of eligible SVs receiving phased genotypes rather than phase-direction accuracy against a truth set. Overall, CycloneSEQ exhibited an advantage in phase-block continuity, whereas HiFi showed better within-block consistency and higher SV co-phasing output coverage.

### 2.6 Depth Requirements and Parameter Adaptation for CycloneSEQ Variant Detection

We assessed CycloneSEQ across a depth gradient from 5× to 90× because the conventional 30× whole-genome sequencing depth may not suit every variant class or platform[12] (Fig. 6a-d). SNV and INDEL F1 increased with depth but showed different responses. Between 30× and 50×, SNV F1 increased by only 0.1727 percentage points, whereas INDEL F1 increased by 3.1988 percentage points (Fig. 6a), indicating that SNV detection had largely stabilized while INDEL detection continued to benefit from additional reads. The four SV callers also showed distinct depth-response patterns, with gains generally diminishing beyond intermediate depths (Fig. 6b,c; Supplementary Tables 17–18).

**Figure 6.**
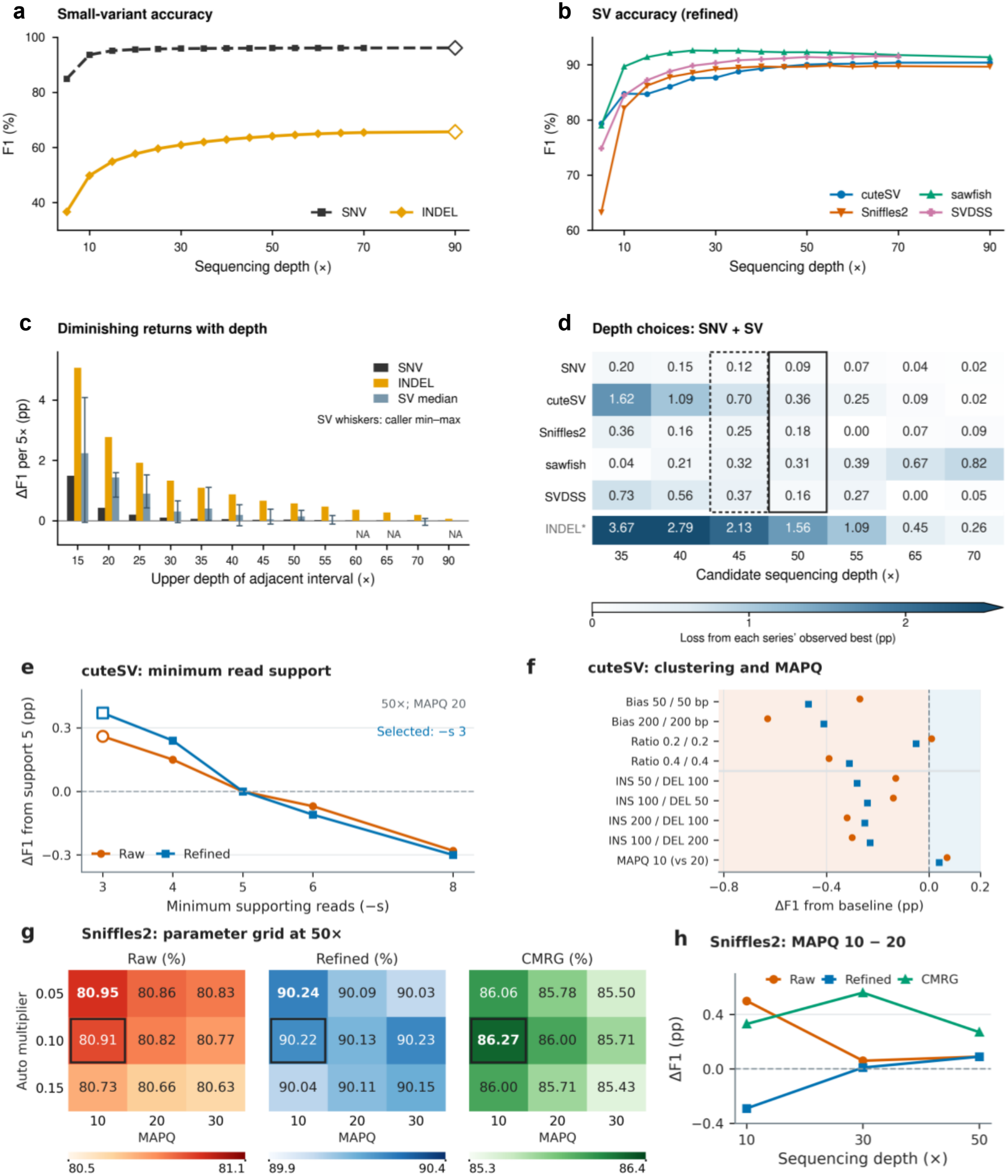
CycloneSEQ variant detection across sequencing depths and parameter settings. HG002 CycloneSEQ reads were analyzed using GRCh38 and minimap2. Depth-response analyses covered 15 nominal depths (5×–70× in 5× increments and 90×). (a) SNV and INDEL F1 scores obtained using Clair3; open diamonds indicate observed maxima. (b) Refined F1 scores for four SV callers: cuteSV, Sniffles2, sawfish, and SVDSS. (c) F1 changes normalized per additional 5× depth; SV bars show the median across callers, with whiskers indicating the minimum and maximum. (d) F1 loss relative to each workflow’s highest observed value. Dashed and solid outlines indicate the first depths meeting the 1- and 0.5-percentage-point (pp) tolerances, respectively, for SNV and all four SV callers (45× and 50×). INDEL is shown separately and excluded from these criteria. (e) Changes in cuteSV raw and refined F1 relative to the baseline supporting-read threshold (-s 5) at 50× and MAPQ 20; open symbols indicate the selected threshold (-s 3). (f) F1 changes following adjustments to cuteSV clustering biases, merging ratios, and MAPQ. The baseline was -s 5, MAPQ 20, INS/DEL clustering biases of 100/100 bp, and merging ratios of 0.3/0.3. (g) Whole-genome raw and refined F1 and CMRG F1 for Sniffles2 at 50× across automatic support multipliers (0.05, 0.10, and 0.15) and MAPQ thresholds (10, 20, and 30). Bold values indicate maxima, and outlined cells mark the selected configuration (0.10, MAPQ 10); heatmaps use independent color scales. (h) F1 differences between MAPQ 10 and MAPQ 20 at 10×, 30×, and 50× with the support multiplier fixed at 0.10. Positive values favor MAPQ 10. All F1 differences are expressed in pp. Alt text: Eight-panel analysis of CycloneSEQ variant detection across sequencing depths and caller settings. SNV and SV performance generally stabilizes at intermediate depths, while INDEL detection continues to improve. Joint SNV and SV depth criteria identify 45× and 50× as candidate depths. Parameter analyses show modest, caller-dependent changes in cuteSV and Sniffles2 performance.

Relative to each workflow’s highest observed F1, 45× was the first tested depth at which SNV and all four SV callers were within 1 percentage point of their maxima. A stricter 0.5-percentage-point tolerance across these five workflows required 50× (Fig. 6d, Supplementary Table 19). INDEL detection remained more depth-sensitive: its F1 at 45× and 50× was still 2.1321 and 1.5580 points below its maximum. When INDEL was included in the joint assessment, 65× was the first depth meeting the 1-point tolerance. Thus, 45×–50× was a candidate range for balancing SNV and SV detection, while higher depth may be needed when INDEL detection is prioritized. A caller-specific analysis using a 0.5-percentage-point tolerance relative to each caller’s own maximum identified operating depths of 20× for sawfish, 35× for Sniffles2, 45× for SVDSS, and 50× for cuteSV (Supplementary Fig. S4; Supplementary Table 27).

Given the favorable SV performance already achieved with sawfish, we further examined whether parameter optimization could improve the performance of cuteSV and Sniffles2 on CycloneSEQ data. Parameter analyses were performed using 50× CycloneSEQ reads aligned to GRCh38 with minimap2 (Fig. 6e,f; Supplementary Table 20). For cuteSV, the minimum supporting-read threshold had the largest effect among the parameters tested. With the MAPQ threshold (‘-q’) fixed at 20, reducing the minimum supporting-read threshold (‘-s’) from five to three reads increased raw F1 from 0.8153 to 0.8179 and refined F1 from 0.9063 to 0.9100, corresponding to gains of 0.26 and 0.37 percentage points, respectively. Further increases in the support threshold progressively reduced both metrics. Increasing the symmetric clustering biases to 200 bp for both insertions and deletions reduced raw and refined F1 by approximately 0.63 and 0.41 percentage points, respectively. Similarly, increasing the merging ratios to 0.4 for both variant types reduced the two metrics by 0.39 and 0.31 percentage points. Asymmetric clustering adjustments did not substantially improve performance, while lowering the MAPQ threshold to 10 yielded only a modest improvement. Among the tested configurations, a minimum supporting-read threshold of three reads combined with a MAPQ threshold of 20 provided the best cuteSV performance.

Sniffles2 showed more limited responses to parameter adjustments (Fig. 6g; Supplementary Table 21). An automatic support multiplier (‘--minsupport-auto-mult’) of 0.05 combined with a MAPQ threshold of 10 produced the highest whole-genome raw and refined F1 scores (0.8095 and 0.9024, respectively). At a multiplier of 0.10, whole-genome F1 remained comparable (0.8091 and 0.9022), while CMRG F1 reached the highest value among the tested combinations (0.8627). Compared with a MAPQ threshold of 20, lowering the threshold to 10 increased CMRG F1 by 0.33, 0.56, and 0.27 percentage points at 10×, 30×, and 50×, respectively, with only minor changes in whole-genome performance (Fig. 6h). Thus, an automatic support multiplier of 0.10 combined with a MAPQ threshold of 10 provided a balanced configuration across the two evaluation regions. Overall, parameter optimization yielded modest, caller- and region-dependent improvements, suggesting that generic parameter adjustment alone may not fully accommodate CycloneSEQ-specific read-quality distributions, error profiles, and variant-support characteristics. Further development of platform-specific models and algorithms may therefore be needed.

## 3. Discussion

In this study, we compared CycloneSEQ, ONT, and HiFi for human genome variant analysis using a common sample, matched sequencing-depth design, and a unified analytical framework. CycloneSEQ produced relatively long reads, achieved comparable reference coverage, and showed overall comparable performance in SNV and SV detection and phase-block continuity. After variant representation normalization, whole-genome SV F1 scores were comparable to those of ONT and HiFi. In CMRG regions, CycloneSEQ achieved higher SV recall than HiFi across all 12 matched conditions, particularly at lower sequencing depths, although precision was reduced in some settings. HiFi retained advantages in per-read accuracy, INDEL detection, and within-block phasing consistency. These results suggest that platform performance cannot be inferred from read length or consensus accuracy alone. They also indicate that sharing the nanopore sensing principle with ONT does not ensure that analytical performance transfers directly to a new platform.

One explanation for these differences is that CycloneSEQ differs from ONT in pore system, chip architecture, library preparation, and basecalling. These differences can affect read-level error profiles, alignment behavior, and the signals that variant callers must interpret. Most existing variant-calling and phasing tools were developed and tuned mainly for ONT or HiFi data, so part of the observed gap may reflect tool compatibility rather than the sequencing platform itself. The parameter-adaptation analysis provides some evidence for this interpretation. Adjusting supporting-read thresholds, mapping quality, and clustering parameters improved selected SV workflows, but the gains were modest and depended on the caller and evaluation region. If parameter tuning were the main limitation, larger and more consistent improvements would be expected. A more likely explanation is that current models do not fully match the error distributions of CycloneSEQ. Platform-specific model development and targeted algorithm adaptation may therefore be more useful than broad parameter sweeps.

The depth-gradient results are practically relevant but should be read with caution[12,13]. For SV detection, 35×–40× was sufficient to approach the highest observed performance in this study. When SNV, INDEL, and SV detection were considered jointly, their depth requirements differed substantially, and 45×–55× represented a candidate range under the conditions tested here. These values should be treated as task-specific guidance rather than universal recommendations. The CMRG results also show a sensitivity–precision trade-off. Higher SV recall at lower depth is useful for discovery and screening, but reduced precision increases the need for validation and interpretation. Similarly, longer phase blocks for CycloneSEQ do not necessarily mean higher within-block phasing accuracy. Downstream applications may need to consider block continuity and base-level phasing correctness separately, especially when phasing information is used for clinical interpretation.

Several limitations should be noted. The evaluation was based mainly on HG002, a well-characterized reference sample, and therefore does not cover the full range of genetic backgrounds, complex clinical variants, or population-specific variation. DNA methylation and other epigenetic readouts were not systematically assessed. In addition, our analyses relied mainly on parameter optimization of existing callers, without model retraining or algorithmic development specifically tailored to CycloneSEQ read-quality distributions and error profiles. Future studies with larger and more diverse cohorts, expanded epigenetic analyses, and platform-specific model training will be needed to test whether the task-dependent differences observed here are stable and to improve performance in complex medically relevant regions.

A practical contribution of this study is the benchmarking design. By matching sample, depth, reference, and alignment strategies, and by separating read-level characteristics from variant-calling and phasing outcomes, the framework allows a new platform to be compared in a task-specific manner. It also helps distinguish differences that are more likely to come from the platform from those that may come from the analytical workflow around it. This distinction matters for emerging long-read technologies, because early performance estimates can be affected by tool compatibility and sequencing depth. The framework is reproducible and can be extended to other platforms as they enter human genomics and precision medicine.

## 4. Methods

### 4.1 Study Design, Sequencing Data, and Read Processing

#### Study design and sequencing data

We evaluated CycloneSEQ, ONT, and HiFi using the GIAB reference sample HG002. The primary comparison comprised nominal depths of 10×, 30×, and 50×, two aligners (minimap2 and Winnowmap), and 18 platform–aligner–depth combinations. Actual read counts, input bases, achieved sequencing depths, and read-length statistics are summarized in Supplementary Table 22. Analyses covered read characteristics, coverage, small variants, SVs, STRs, MEIs, low-frequency SV candidates, and haplotype phasing. CycloneSEQ was additionally assessed across a depth gradient and in caller parameter analyses. HG002 was the only biological sample; all other conditions were analytical, not biological replicates.

CycloneSEQ data were generated on the G400-ER platform using the S1 biochemical system and deposited in CNGB (project CNP0010497[14]; DOI: 10.26036/CNP0010497; sample CNS1627232; experiment CNX1434007; runs CNR1668107-CNR1668140).The Normal-Long dataset comprised 34 FASTQ files from run 260F300139011 (22,270,162 reads; 360,814,190,492 bases), generated with software V1.3.1.14 and basecalling model G400-ER_DNA_S1_basic_0.9.6. ONT data were from GIAB giab_2025.01 (HG002 PAW70337[15]; SUP model). HiFi data were from the PacBio Revio 2024Q4 GIAB dataset[16]; two HG002 runs were merged, with CCS 8.2.0 recorded in the first run header. Supplied BAMs were used without additional basecalling. Input accessions and public resource locations are provided in Supplementary Table 24, while verified software and model identifiers are summarized in Supplementary Table 23.

#### Read extraction, subsampling, and sequencing depth

BAM inputs were converted to FASTQ using samtools fastq[17] -n -F 0x900. Input depth was total input bases divided by the GRCh38 FASTA length (3,217,346,917 bp), not aligned benchmark coverage. Complete reads were sampled using a streaming Bernoulli AWK program. Primary 50× subsets were generated first, followed by nested 30× and 10× subsets. Initial seeds were 20260616 for CycloneSEQ/ONT and 20260617 for HiFi; subsequent stages used offsets of +30 and +10. Identical reads were used for both aligners. One subsample was generated per condition, without replicates or confidence intervals. The nominal 50× ONT dataset contained 153,684,735,368 bases (47.77× actual depth); all available reads were used.

Read-length statistics were generated with NanoPlot 1.47.0[18,19]. Read N50 was the length at which cumulative bases reached 50% of total input bases. Read-length summaries included unmapped reads; joint read-length/concordance distributions included only reads with evaluable alignments.

#### Reference genomes, alignment, and coverage assessment

GRCh38 (3,217,346,917 bp, including primary, mitochondrial, and alternate sequences) was the primary reference[20]. Reads were aligned using minimap2 2.30-r1287[21,22] (-ax map-ont for CycloneSEQ/ONT; -ax map-hifi for HiFi), with -Y and --MD. Winnowmap 2.03[23,24] was used for sensitivity analyses with platform-specific presets and high-frequency k-mer lists generated by meryl 1.4.1[25] (k=15, distinct=0.9998; top 0.02% frequency). GRCh38 coverage breadth was covered bases divided by the complete FASTA length, including N bases and alternate sequences, using default samtools coverage filters and no additional MAPQ threshold. Primary mapping rate was mapped primary records divided by all primary records, including unmapped records (samtools flagstat).

For sample-matched coverage, reads were aligned to the HG002 v1.2 diploid assembly[26] using minimap2 with -I 8G --eqx -Y --MD --secondary=no; mitochondrial sequences were retained. Evaluation included A/C/G/T bases across 46 nuclear haplotype chromosomes, excluding v1.2.excluded_regions.v1.bed (5,962,475,188 of 5,999,413,648 bases). Only primary alignments and M, =, and X CIGAR operations contributed, without MAPQ or base-quality filters. Absolute coverage values from the two references were not directly compared because regions and filters differed.

#### Read-concordance assessment

Read concordance was assessed from primary alignments to GRCh38 chr1–chr22, chrX, and chrY, restricted to 2,923,715,986 reference A/C/G/T bases without an additional MAPQ filter. A custom program parsed CIGAR and MD tags to count matched alignment columns (M), substitutions (S), insertions (I), and deletions (D). Only indels ≤50 bp were included; longer events, clipping, and unmapped bases were excluded. Insertions required evaluable flanking reference bases within the primary alignment span.

The error proportion and concordance quality score were defined as follows:

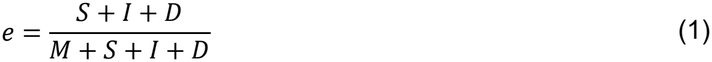

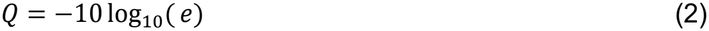

Pooled Q was calculated from aggregated counts. We reported per-read median and 10th–90th percentiles and pooled Q. GRCh38 concordance includes genuine HG002–reference differences and is not a direct sequencing-error estimate.

A sensitivity analysis used the HG002 v1.2 assembly. Differences matching an official alternate allele on the other haplotype were corrected only when the read covered the allele and flanks and the reconstructed sequence matched ALT. Of 5,293,391 heterozygous records, 86 with REF inconsistent with FASTA were excluded. Analyses covered indels ≤50 bp and all indels, with and without correction and with MAPQ ≥20.

### 4.2 Variant Calling and Benchmark Evaluation

#### Small-variant calling and evaluation

Small variants were called with Clair3 1.0.4 [27,28]. CycloneSEQ used the ONT r941_prom_sup_g5014 model as a surrogate; ONT used r1041_e82_400bps_sup_v500 and HiFi used hifi_revio. The --platform=ont option was used for nanopore data and --platform=hifi for HiFi. Shared parameters were --snp_min_af=0.08, --min_mq=5, --min_coverage=2, and --qual=2. For nanopore data, --indel_min_af, --var_pct_full, --ref_pct_full, and --var_pct_phasing were 0.15, 0.7, 0.1, and 0.8; HiFi values were 0.08, 0.3, 0.3, and 0.7. Comparisons therefore represent platform-specific workflows rather than identical model conditions.

The GIAB HG002 GRCh38 v5.0q VCF and BED were used as truth[10,29]. Evaluation used hap.py 0.3.15[30,31] with RTG Tools 3.13 (vcfeval)[32,33], --pass-only, --preprocess-truth, and --bcftools-norm. FORMAT/AD was removed from an evaluation copy of the truth VCF; REF, ALT, and GT were retained. Truth and candidate VCFs were normalized and sorted using bcftools. PASS SNV and INDEL results were extracted from happy.summary.csv.

Precision, recall, and F1 score were reported and calculated as follows:

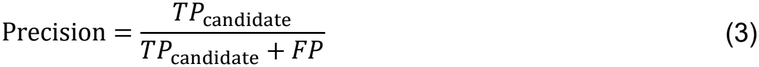

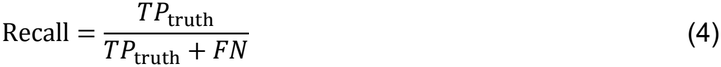

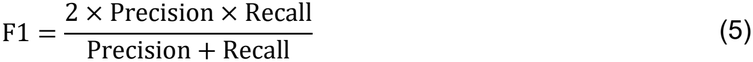

where TP, FP, and FN represent true-positive, false-positive, and false-negative variant calls, respectively. Precision used candidate calls and recall the truth set; TP record counts may differ because variant representations can differ.

#### Structural-variant calling and evaluation

SVs were called with cuteSV 2.1.3[34,35], Sniffles2 2.7.1[36,37], sawfish 2.2.1[38], and SVDSS 2.1.0 [39,40] (minimum length, 50 bp). cuteSV used --genotype; minimum supporting reads were 3 at 10× and 10 at 30×/50×. CycloneSEQ/ONT used INS/DEL clustering biases of 100/100 bp and merging ratios of 0.3/0.3; HiFi used 1,000/1,000 bp and 0.9/0.5. Sniffles2 used --minsvlen 50, --mapq 20, and automatic support thresholds. Sawfish used discover and single-sample joint-call steps (--min-indel-size 50 during discovery); SVDSS used a reference FMD index and run_svdss -q 20 -p 0.98 -s 2 -l 50.

Whole-genome evaluation used the GIAB HG002 GRCh38 v5.0q SV VCF/BED. Difficult medically relevant regions were evaluated separately using the GIAB CMRG SV benchmark v0.01[11,41]. Truvari 5.1.1[42,43] bench used --passonly --pick ac -r 2000 -C 5000. Representation refinement used Truvari refine with MAFFT 7.526[44,45], candidate.refine.bed, -u, and --auto. Raw metrics came from summary.json and refined metrics from refine.variant_summary.json; refined metrics covered refined and unaffected records across the full call set, not only the local phab_bench subset. SV detection F1 and genotype F1 were reported separately. Minimap2 was primary and Winnowmap was used for sensitivity analysis.

### 4.3 Repeat-Associated Variants and Low-Frequency SV Candidates

STR genotyping used TRGT 5.1.0-ec66463[46] (--preset wgs --karyotype XY) and an archived GRCh38 catalog of 171,146 loci [47]; the primary comparison used 30× minimap2 alignments. Callability was the proportion of loci with complete genotypes. Length concordance was assessed against HiFi 30× by matching TRID loci and pairing sorted FORMAT/AL allele lengths. Exact concordance required identical lengths; 5-bp concordance allowed differences ≤5 bp. Ploidy mismatches were discordant. The denominator included loci genotyped in both datasets; calls without usable AL values were not concordant. This is locus-level concordance, not accuracy against an independent truth set.

MEIs were detected with xTea_long_release_v0.1.0 [48] using 30× alignments, --min 4000 -f 31 -y 15 --clean, archived RepeatMasker annotations, the L1 consensus, and the repeat library. Alu, LINE1, SVA, and HERV counts came from final merged family files; Combined-only records were excluded.

Low-frequency SV candidates were called from 30× minimap2 and Winnowmap alignments using Sniffles2 --mosaic mode[36] (--minsvlen 50, --mapq 20, --mosaic-af-min 0.05, --mosaic-af-max 0.20, --max-svlen-mosaic 50000), without germline inclusion. Counts included all VCF records; PASS counts were recorded separately. VAF was retrieved from INFO/FORMAT fields, with read counts as fallback. Candidates were grouped into 0.05≤VAF<0.10 and 0.10≤VAF≤0.20 and classified as DEL, INS, DUP, INV, or BND.

### 4.4 Haplotype Phasing and Evaluation

LongPhase 2.0.2[49,50] and WhatsHap 2.8[51,52] were used across 18 platform–aligner–depth combinations, yielding 36 SNP-phasing and 18 LongPhase SV co-phasing evaluations. Inputs were Clair3 1.0.4 merge_output.vcf.gz files, corresponding BAMs, and GRCh38; no additional alignment or variant calling was performed.

For LongPhase, biallelic heterozygous SNPs were selected using bcftools view -m2 -M2 -v snps -g het and phased with Sniffles2 SVs (--output-rnames, --minsvlen 50, --mapq 20) using --ont or --pb as appropriate. WhatsHap phase used the complete Clair3 VCF/BAM with --reference, --ignore-read-groups, and --tag PS; --indels was disabled. Truth data were used only for evaluation.

Evaluation used 1,905,464 common biallelic heterozygous autosomal SNPs shared by GIAB v5.0q and all Clair3 call sets within the autosomal benchmark BED. WhatsHap stats --only-snvs and compare --only-snvs --ignore-sample-name were used against the phased truth set. Switch-error rate was total all_switches/all_assessed_pairs; blockwise Hamming error was total blockwise_hamming after orientation adjustment divided by covered_variants. Common-marker phasing proportion was covered_variants/1,905,464.

Raw phase-block N50 was calculated using inclusive genomic spans restricted to common markers:

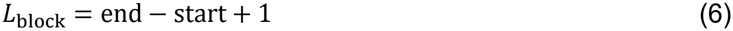

For switch-cut corrected N50, switch-error intervals [start_0_, end) reported by WhatsHap were converted to 1-based coordinates and split at the midpoint:

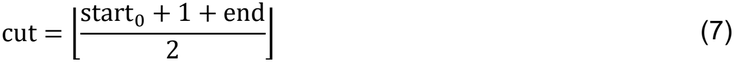

Phase blocks were split at unique cut positions, and N50 was recalculated from the resulting segments. The percentage reduction in N50 was defined as:

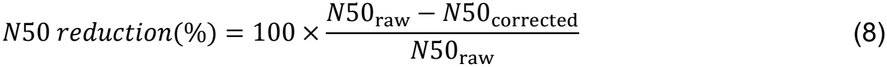

NG50 was calculated using the autosomal reference length of 2,875,001,522 bp. LongPhase SV co-phasing yield was calculated as the number of phased heterozygous SV records in the LongPhase output divided by the total number of heterozygous SV records in that output:

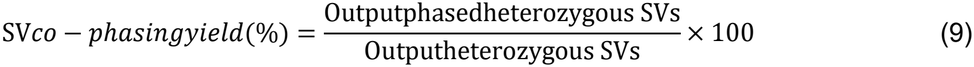

For completeness, input-based co-phasing fractions, calculated using input heterozygous SVs as the denominator, together with genotype changes, were also retained in Supplementary Table 16.

### 4.5 CycloneSEQ Depth and Parameter Optimization

The CycloneSEQ depth series used minimap2 and 15 nominal depths (5×–70× in 5× increments and 90×). Existing 10×, 30×, and 50× subsets were reused; other subsets were Bernoulli-sampled from original FASTQs using seed 20260616 and were not strictly nested. SNV/INDEL F1 scores used Clair3 1.0.4 and r941_prom_sup_g5014; SV results came from Truvari refine. cuteSV support thresholds were 2, 3, 5, 7, and 8 at 5×–25×, respectively, and 10 at ≥30×. Sawfish at 60× and SVDSS at 90× were unavailable.

For each workflow *j*, performance loss at sequencing depth *d* was defined relative to its highest observed F1 across all tested depths:

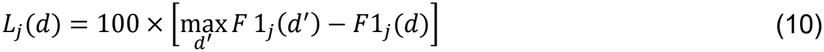

where *L_j_*(*d*) is expressed in percentage points (pp). Joint candidate depths required valid results for SNV and all four SV callers. The lowest tested depth satisfying a maximum performance loss of either 1 pp or 0.5 pp across these workflows was selected. INDELs were evaluated separately and included in an additional six-workflow sensitivity analysis.

The F1 gain between adjacent sequencing depths was normalized per 5× increase:

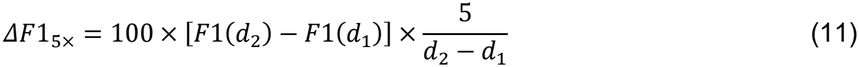

where *d*_1_ and *d*_2_ represent adjacent tested depths. The 70×–90× interval was normalized over its actual 20× span. Both metrics were expressed in percentage points.

Parameter optimization used the 50× CycloneSEQ/minimap2 dataset. cuteSV comparisons tested -s 3, 4, 5, 6, or 8; symmetric clustering biases of 50 or 200 bp; merging ratios of 0.2 or 0.4; asymmetric INS/DEL biases of 50/100, 100/50, 200/100, or 100/200 bp; and MAPQ 10, against a baseline of -s 5, MAPQ 20, 100/100-bp biases, and 0.3/0.3 merging ratios. One parameter was changed per comparison; the optimization baseline (-s 5) differed from -s 10 in the primary 50× comparison. Sniffles2 --minsupport-auto-mult values of 0.05, 0.10, and 0.15 were combined with MAPQ 10, 20, and 30, with --minsupport auto and minimum SV length 50 bp fixed. Whole-genome raw/refined F1 and CMRG raw F1 informed the recommended setting; at multiplier 0.10, MAPQ 10 and 20 were compared at 10×, 30×, and 50×.

### 4.6 Statistical Analysis and Computational Reproducibility

Variant performance was summarized using precision, recall, and F1. Across four SV callers, medians, interquartile ranges, and minimum-to-maximum ranges were reported. Platform differences were expressed in percentage points; variant classes and benchmark regions were analyzed separately. HG002 was the only biological sample (n=1), without independent biological replicates. The two HiFi runs were merged as one dataset, and callers were analytical workflows, not biological replicates. Results are descriptive; no inferential tests or replicate-based confidence intervals were calculated. PR plots show fixed operating points.

Fixed seeds and consistent sampling were used, with identical sampled reads across aligners. Software versions, references, benchmarks, and parameters were documented. Supplementary methods, figures, and tables are provided in Additional file 1, while machine-readable source data are provided in Additional file 2.

## Availability of Source Code and Requirements

All benchmark scripts are available at https://github.com/yqwang1115/long-read-variant-benchmark-paper under the MIT License. Version v1.0.0 is archived at https://doi.org/10.5281/zenodo.24970218. Software requirements and usage instructions are provided in the repository README.

## Additional Files

Additional file 1: Supplementary Material.docx. Format: DOCX. Title: Supplementary methods, figures, and tables. Description: Supplementary methods, Supplementary Figures S1 – S4, Supplementary Tables 1– 24, and detailed descriptions of the source data for Supplementary Tables 25–27.

Additional file 2: Supplementary Material.xlsx. Format: XLSX. Title: Machine-readable supplementary source data. Description: Full electronic source data for Supplementary Tables 4, 21, 25, 26, and 27, including read-length – quality density bins, Sniffles2 parameter comparisons, alignment and coverage metrics, Winnowmap SV benchmarking results, and CycloneSEQ SV depth-response analyses.

## List of abbreviations

CCS: circular consensus sequencing
CMRG: challenging medically relevant genes
DEL: deletion
DUP: duplication
GIAB: Genome in a Bottle
INDEL: insertion/deletion
INS: insertion
INV: inversion
MAPQ: mapping quality
MEI: mobile element insertion
NG50: reference-normalized N50 statistic
ONT: Oxford Nanopore Technologies
PacBio: Pacific Biosciences
Pp: percentage points
PR: precision-recall
SNP: single-nucleotide polymorphism
SNV: single-nucleotide variant
STR: short tandem repeat
SV: structural variant
T2T: telomere-to-telomere
VAF: variant allele fraction

## Authors Contributions

TJ conceived the project. YW conducted the computational analysis and visualization. YW and SC carried out the experiments. TJ and YW drafted the manuscript. All authors contributed to the editing process and approved the final manuscript.

## Data Availability

Sequencing data. The CycloneSEQ sequencing reads used in this study are publicly available from the China National GeneBank Sequence Archive (CNSA) under accession number CNP0010497 (https://doi.org/10.26036/CNP0010497). The source locations and access information for the HG002 ONT and HiFi datasets are provided in Supplementary Table 24.

Benchmark and reference data. The GIAB HG002 v5.0q benchmark VCF and BED files, the CMRG v0.01 SV benchmark, and the HG002 v1.2 diploid assembly resources were obtained from their respective public repositories. The corresponding repository links and accession information are provided in the Supplementary Materials.

Derived data and supplementary materials. Supplementary figures, methods, and supporting tables are provided in Additional file 1. Machine-readable source data underlying Supplementary Tables 4, 21, 25, 26, and 27 are provided in Additional file 2.

Analysis code. The scripts used for data processing, variant analysis, benchmarking, and figure generation are available at https://github.com/yqwang1115/long-read-variant-benchmark-paper.

## Acknowledgements

We sincerely thank the China National GeneBank Sequence Archive (CNSA) for its technical support.

## References

1. Logsdon GA, Vollger MR, Eichler EE. Long-read human genome sequencing and its applications. Nat Rev Genet. 2020; doi: 10.1038/s41576-020-0236-x.

2. Qiao W, Yang Y, Sebra R, Mendiratta G, Gaedigk A, Desnick RJ, et al.. Long-Read Single Molecule Real-Time Full Gene Sequencing of Cytochrome P450-2D6. Hum Mutat. 2016; doi: 10.1002/humu.22936.

3. Eisfeldt J, Ek M, Nordenskjöld M, Lindstrand A. Toward clinical long-read genome sequencing for rare diseases. Nat Genet. United States; 2025; doi: 10.1038/s41588-025-02160-y.

4. Liao W-W, Asri M, Ebler J, Doerr D, Haukness M, Hickey G, et al.. A draft human pangenome reference. Nature. England; 2023; doi: 10.1038/s41586-023-05896-x.

5. Wenger AM, Peluso P, Rowell WJ, Chang P-C, Hall RJ, Concepcion GT, et al.. Accurate circular consensus long-read sequencing improves variant detection and assembly of a human genome. Nat Biotechnol. United States; 2019; doi: 10.1038/s41587-019-0217-9.

6. Jain M, Koren S, Miga KH, Quick J, Rand AC, Sasani TA, et al.. Nanopore sequencing and assembly of a human genome with ultra-long reads. Nat Biotechnol. United States; 2018; doi: 10.1038/nbt.4060.

7. Nurk S, Koren S, Rhie A, Rautiainen M, Bzikadze AV, Mikheenko A, et al.. The complete sequence of a human genome. Science. United States; 2022; doi: 10.1126/science.abj6987.

8. Liu YH, Luo C, Golding SG, Ioffe JB, Zhou XM. Tradeoffs in alignment and assembly-based methods for structural variant detection with long-read sequencing data. Nat Commun. England; 2024; doi: 10.1038/s41467-024-46614-z.

9. Liang H, Zou Y, Wang M, Hu T, Wang H, He W, et al.. Efficiently constructing complete genomes with CycloneSEQ to fill gaps in bacterial draft assemblies. GigaByte Hong Kong China. China; 2025; doi: 10.46471/gigabyte.154.

10. Genome in a Bottle Consortium. GIAB HG002 v5.0q small- and structural-variant benchmark.

11. Wagner J, Olson ND, Harris L, McDaniel J, Cheng H, Fungtammasan A, et al.. Curated variation benchmarks for challenging medically relevant autosomal genes. Nat Biotechnol. United States; 2022; doi: 10.1038/s41587-021-01158-1.

12. Harvey WT, Ebert P, Ebler J, Audano PA, Munson KM, Hoekzema K, et al.. Whole-genome long-read sequencing downsampling and its effect on variant-calling precision and recall. Genome Res. United States; 2023; doi: 10.1101/gr.278070.123.

13. Eveleigh RJM, Reiling SJ, Galvez JH, Bourgey M, Ragoussis J, Bourque G. Benchmarking of sequencing technologies defines optimal strategies for genetic variants detection in a human genome. Genome Biol. England; 2026; doi: 10.1186/s13059-026-04048-4.

14. CNGB Sequence Archive. WGS Data from GIAB standard sample HG002 on the Cyclone G400-ER platform.

15. Oxford Nanopore Technologies. Oxford Nanopore GIAB 2025.01: HG002 PAW70337 SUP basecalls.

16. Pacific Biosciences. Public Revio 2024Q4 WGS GIAB trio data.

17. Danecek P, Bonfield JK, Liddle J, Marshall J, Ohan V, Pollard MO, et al.. Twelve years of SAMtools and BCFtools. GigaScience. United States; 2021; doi: 10.1093/gigascience/giab008.

18. De Coster W, Rademakers R. NanoPack2: population-scale evaluation of long-read sequencing data. Bioinformatics. 2023; doi: 10.1093/bioinformatics/btad311.

19. De Coster W(2026,). NanoPlot. (Version 1.47.0). https://pypi.org/project/nanoplot/1.47.0/

20. Genome Reference Consortium. Genome Reference Consortium human build 38 (GRCh38).

21. Li H. Minimap2: pairwise alignment for nucleotide sequences. Bioinforma Oxf Engl. England; 2018; doi: 10.1093/bioinformatics/bty191.

22. Li H. Minimap2. (Version 2.30-r1287). https://github.com/lh3/minimap2/releases/tag/v2.30

23. Jain C, Rhie A, Hansen NF, Koren S, Phillippy AM. Long-read mapping to repetitive reference sequences using Winnowmap2. Nat Methods. United States; 2022; doi: 10.1038/s41592-022-01457-8.

24. Jain C(2021,). Winnowmap. (Version 2.03). https://github.com/marbl/Winnowmap/releases/tag/v2.03

25. Meryl developers. meryl. (Version 1.4.1). https://github.com/marbl/meryl/releases/tag/v1.4.1

26. Telomere-to-Telomere Consortium. A complete diploid human genome: HG002 v1.2.

27. Clair3 developers. Clair3. (Version 1.0.4). https://bioconda.github.io/recipes/clair3/README.html

28. Zheng Z, Li S, Su J, Leung AW-S, Lam T-W, Luo R. Symphonizing pileup and full-alignment for deep learning-based long-read variant calling. Nat Comput Sci. United States; 2022; doi: 10.1038/s43588-022-00387-x.

29. Olson ND, Dwarshuis N, Hansen NF, Koren S, Rhie A, McDaniel JH, et al.. The Genome In A Bottle HG002 assembly-based variant benchmark set enables comprehensive benchmarking of small and structural variants. bioRxiv. 2026; doi: 10.64898/2026.09.23.752440.

30. Krusche P, Trigg L, Boutros PC, Mason CE, De La Vega FM, Moore BL, et al.. Best practices for benchmarking germline small-variant calls in human genomes. Nat Biotechnol. United States; 2019; doi: 10.1038/s41587-019-0054-x.

31. Illumina. hap.py. (Version 0.3.15). https://github.com/Illumina/hap.py/releases/tag/v0.3.15

32. Cleary JG, Braithwaite R, Gaastra K, Hilbush BS, Inglis S, Irvine SA, et al.. Comparing Variant Call Files for Performance Benchmarking of Next-Generation Sequencing Variant Calling Pipelines. bioRxiv. 2015; doi: 10.1101/023754.

33. Real Time Genomics. RTG Tools. (Version 3.13). https://github.com/RealTimeGenomics/rtg-tools/releases/tag/3.13

34. Jiang T, Liu Y, Jiang Y, Li J, Gao Y, Cui Z, et al.. Long-read-based human genomic structural variation detection with cuteSV. Genome Biol. England; 2020; doi: 10.1186/s13059-020-02107-y.

35. cuteSV developers. cuteSV. (Version 2.1.3). https://pypi.org/project/cutesv/2.1.3/

36. Smolka M, Paulin LF, Grochowski CM, Horner DW, Mahmoud M, Behera S, et al.. Detection of mosaic and population-level structural variants with Sniffles2. Nat Biotechnol. United States; 2024; doi: 10.1038/s41587-023-02024-y.

37. Sniffles developers(2025,). Sniffles2. (Version 2.7.1). https://pypi.org/project/sniffles/2.7.1/

38. Saunders CT, Holt JM, Baker DN, Lake JA, Belyeu JR, Kronenberg Z, et al.. Sawfish: improving long-read structural variant discovery and genotyping with local haplotype modeling. Bioinforma Oxf Engl. England; 2025; doi: 10.1093/bioinformatics/btaf136.

39. Denti L, Khorsand P, Bonizzoni P, Hormozdiari F, Chikhi R. SVDSS: structural variation discovery in hard-to-call genomic regions using sample-specific strings from accurate long reads. Nat Methods. United States; 2023; doi: 10.1038/s41592-022-01674-1.

40. SVDSS developers(2025,). SVDSS. (Version 2.1.0). https://anaconda.org/channels/bioconda/packages/svdss/files

41. Genome in a Bottle Consortium. HG002 GRCh38 challenging medically relevant genes structural-variant benchmark v0.01.

42. English AC, Menon VK, Gibbs RA, Metcalf GA, Sedlazeck FJ. Truvari: refined structural variant comparison preserves allelic diversity. Genome Biol. England; 2022; doi: 10.1186/s13059-022-02840-6.

43. English AC. Truvari. (Version 5.1.1). https://pypi.org/project/truvari/5.1.1/

44. Katoh K, Standley DM. MAFFT multiple sequence alignment software version 7: improvements in performance and usability. Mol Biol Evol. 2013; doi: 10.1093/molbev/mst010.

45. Katoh K(2024,). MAFFT. (Version 7.526). https://mafft.ddbj.nig.ac.jp/alignment/software/

46. Dolzhenko E, English A, Dashnow H, De Sena Brandine G, Mokveld T, Rowell WJ, et al.. Characterization and visualization of tandem repeats at genome scale. Nat Biotechnol. United States; 2024; doi: 10.1038/s41587-023-02057-3.

47. Dolzhenko E, English A. Repeat catalogs for TRGT.

48. Chu C, Borges-Monroy R, Viswanadham VV, Lee S, Li H, Lee EA, et al.. Comprehensive identification of transposable element insertions using multiple sequencing technologies. Nat Commun. England; 2021; doi: 10.1038/s41467-021-24041-8.

49. Lin J-H, Chen L-C, Yu S-C, Huang Y-T. LongPhase: an ultra-fast chromosome-scale phasing algorithm for small and large variants. Bioinforma Oxf Engl. England; 2022; doi: 10.1093/bioinformatics/btac058.

50. LongPhase developers. LongPhase. (Version 2.0.2). https://bioconda.github.io/recipes/longphase/README.html

51. Martin M, Patterson M, Garg S, Fischer SO, Pisanti N, Klau GW, et al.. WhatsHap: fast and accurate read-based phasing. bioRxiv. 2016; doi: 10.1101/085050.

52. WhatsHap developers(2025,). WhatsHap. (Version 2.8). https://whatshap.readthedocs.io/en/latest/changes.html#v2-8-2025-06-08

