## Additional file 1 for "Comprehensive Performance Evaluation of Emerging Long-Read Sequencing Technologies"

### Additional Files

### Alignment sensitivity and coverage against a sample-matched reference

Winnowmap recapitulated the general GRCh38 coverage pattern observed with minimap2 (Supplementary Figure S1a, b). At 30×, GRCh38 breadth with Winnowmap was 93.31% for CycloneSEQ, 93.12% for ONT and 92.94% for HiFi. The corresponding primary mapping rates were 99.33%, 98.32% and 100.00% as rounded. Breadth increased from 10× to 50× and the primary mapping rate was broadly stable over this interval.

With minimap2 against HG002 v1.2, ONT covered 99.999% of reliable nuclear reference bases at 30×, followed by CycloneSEQ at 99.88% and HiFi at 99.39% (Supplementary Figure S1c, d). CycloneSEQ breadth increased from 98.98% at 10× to 99.92% at 50×. At 30×, primary mapping rates were 99.93% for HiFi, 99.38% for CycloneSEQ and 98.25% for ONT. The GRCh38 and sample-matched analysis used different reference denominators and alignment filters.

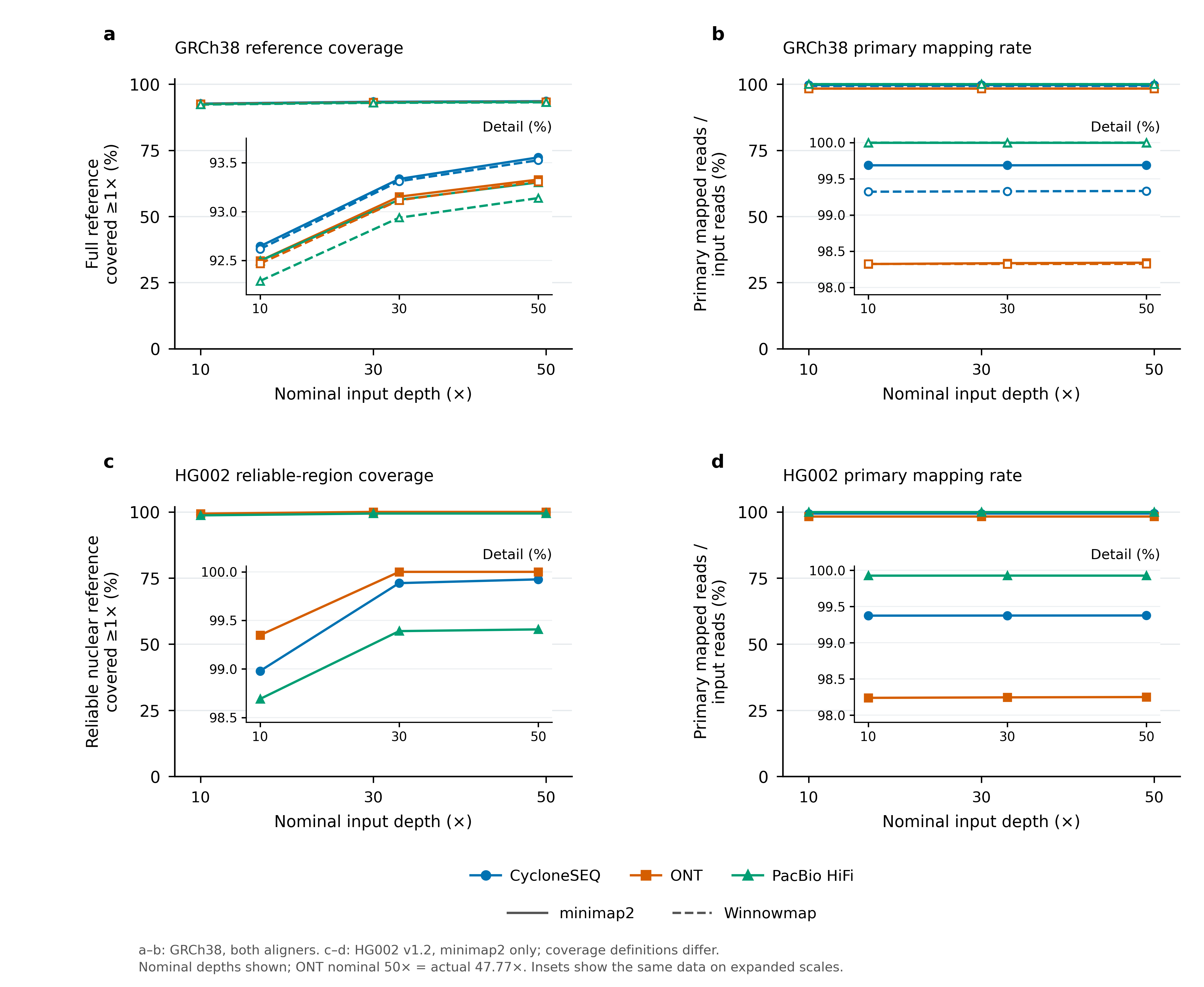

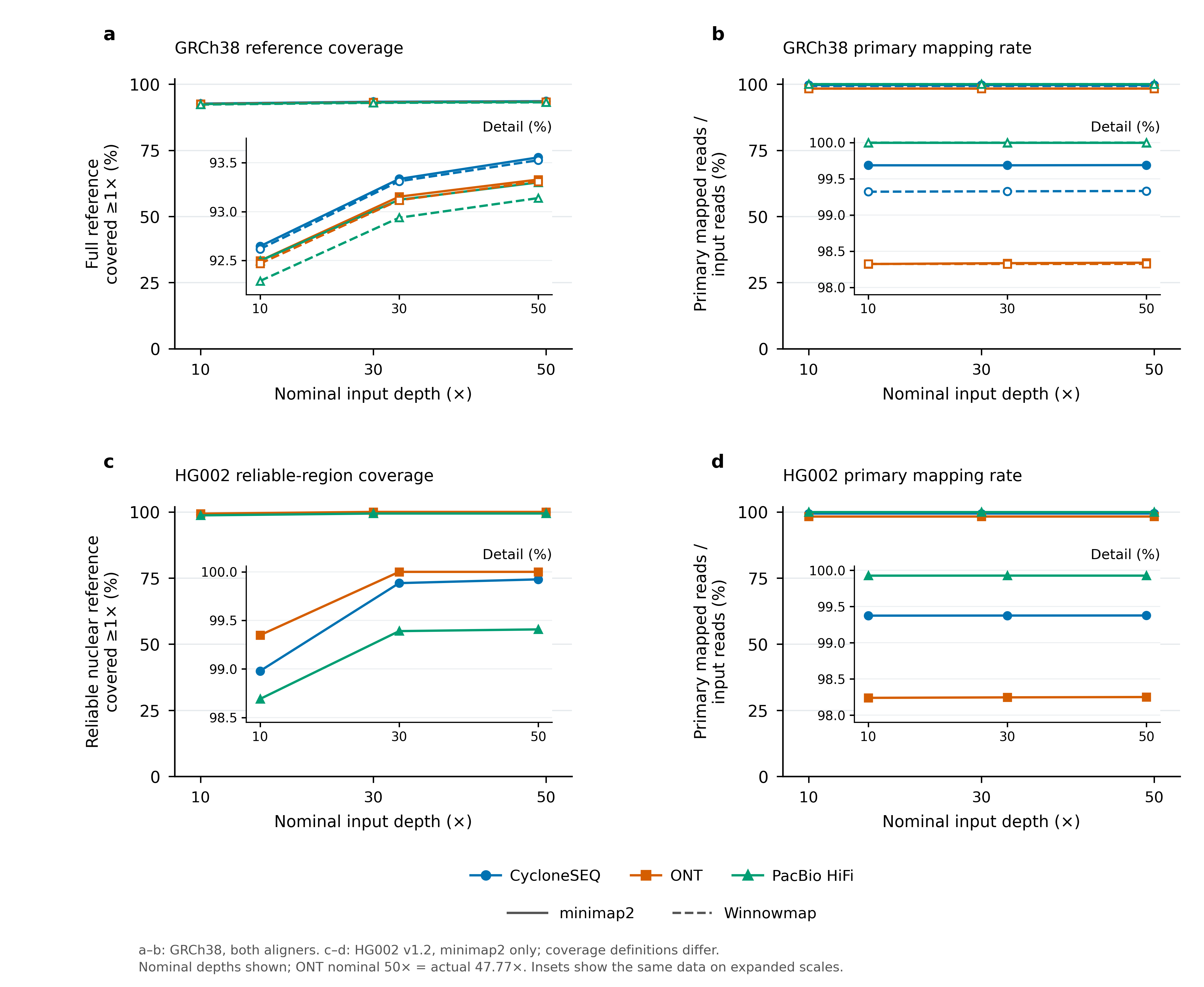

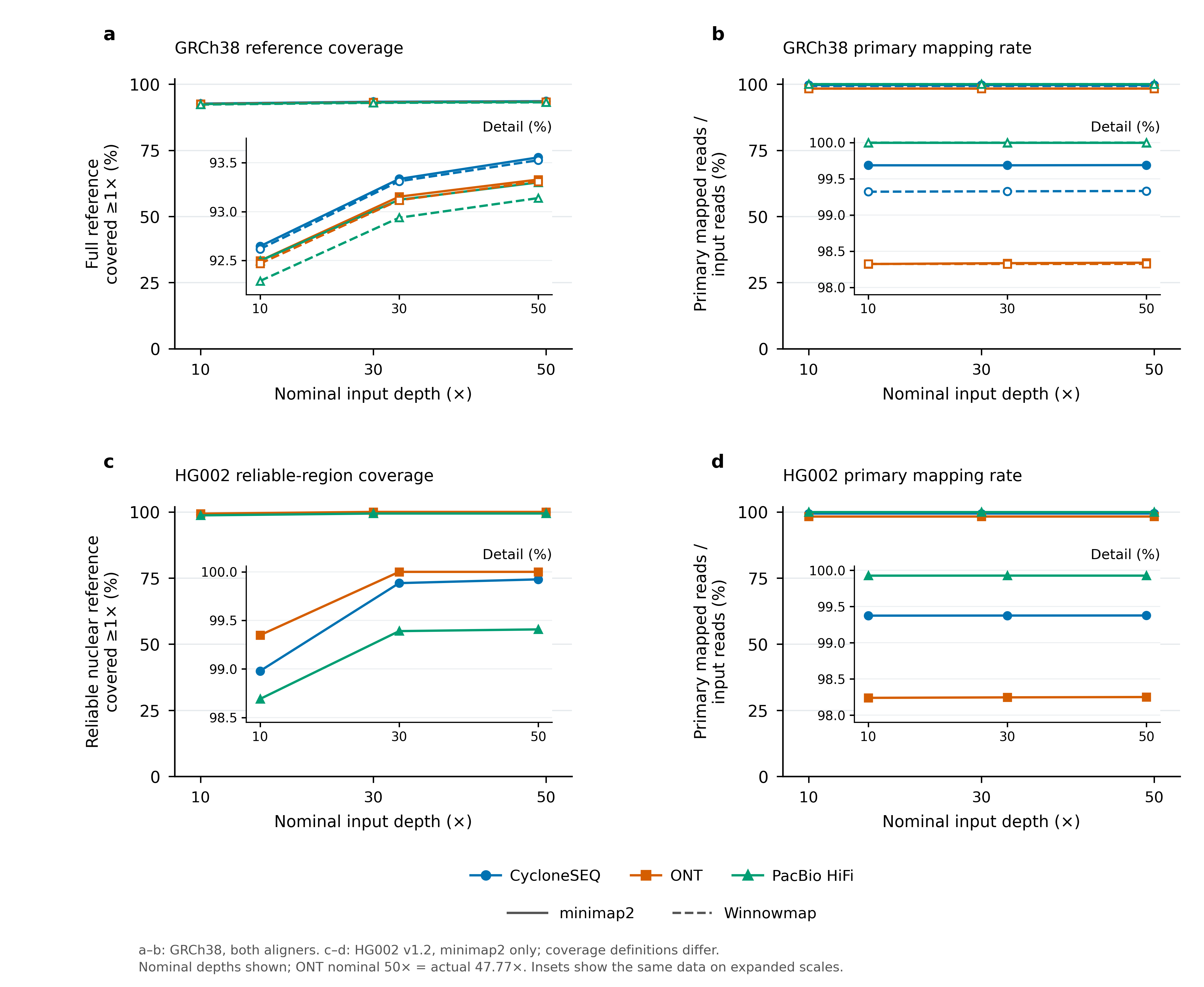

Supplementary Figure S1. Reference breadth and primary mapping rates under different alignment conditions. (a and b) GRCh38 coverage breadth and primary mapping rates at 10×, 30× and 50×, using minimap2 and Winnowmap. (c and d) Coverage breadth and primary mapping rates against the HG002 v1.2 diploid assembly, using minimap2. GRCh38 breadth uses the full reference length and includes supplementary alignments. HG002 v1.2 breadth uses primary alignments in reliable nuclear A, C, G and T positions after exclusion of designated uncertain regions. Primary mapping rate is the fraction of input reads with a primary alignment. Insets expand the indicated ranges. Source data for panels a–d are provided in Supplementary Table 25 (Additional file 2, worksheets Table 25（parts a–d）).

### Structural variant (SV) analysis with Winnowmap

The four SV callers were evaluated at matched depths after aligning each dataset to GRCh38 with Winnowmap. Within GIAB v5.0q, raw and refined F1 generally improved with depth, with most gains from 10× to 30×. At 50×, median refined F1 was 0.9200 for ONT, 0.9110 for HiFi and 0.9052 for CycloneSEQ (Supplementary Figure S2a, b).

Within CMRG, at 10×, median F1 reached 0.7958 for CycloneSEQ and 0.7401 for HiFi, a difference of 5.57 percentage points. At 30×, median F1 was 0.8522 for CycloneSEQ, 0.8579 for ONT and 0.8502 for HiFi. Precision and recall varied by caller and benchmark region (Supplementary Figure S2c-f).

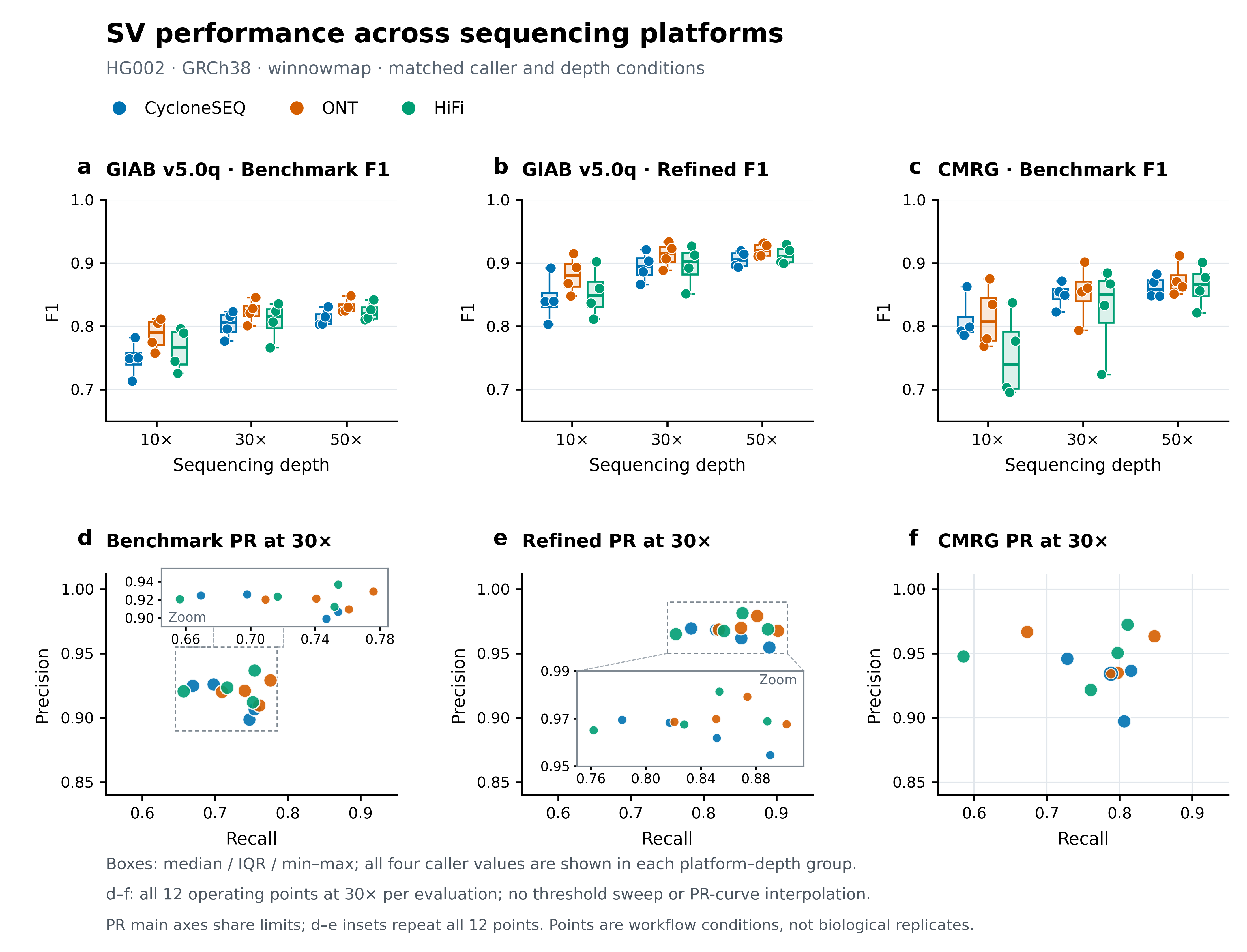

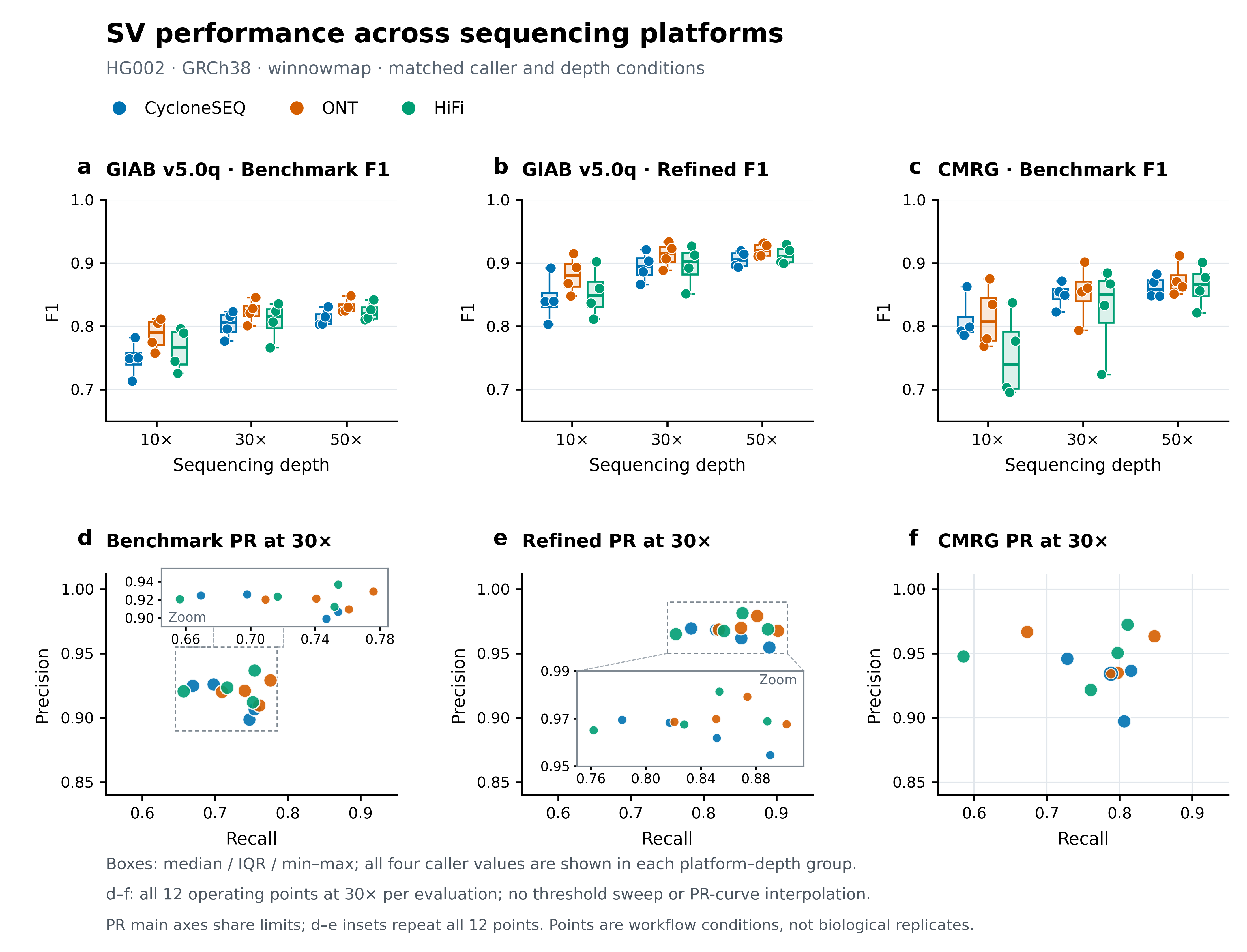

Supplementary Figure S2. Structural variant detection after Winnowmap alignment to GRCh38. (a-c) GIAB v5.0q raw F1, GIAB v5.0q refined F1 and CMRG raw F1 at 10×, 30× and 50×. Each group contains the cuteSV, Sniffles2, sawfish and SVDSS results. Boxes show interquartile ranges, lines the median and whiskers the minimum and maximum. Points represent individual callers. (d-f) Precision and recall at 30× for the corresponding benchmarks. Insets enlarge the indicated regions. Overlapping results may be shown with two-color symbols. F1 measures variant detection. Points compare fixed workflows rather than a threshold sweep, and the four callers are analytical comparisons on the same sample. Caller-level source data and box summaries are provided in Supplementary Table 26 (Additional file 2, worksheets Table 26（parts a–b）).

### Switch-error correction and SV co-phasing

For each workflow, phase blocks were cut at the midpoints of intervals where WhatsHap compare detected switch errors. Both Figure 5 and Supplementary Figure S3 use the Clair3 1.0.4 call sets and the same 1,905,464 autosomal biallelic heterozygous SNPs shared by all 18 inputs and GIAB v5.0q truth within GRCh38 benchmark regions. Corrected N50 was lower than raw N50 in every condition. The midpoint cut is a deterministic sensitivity analysis rather than an exact localization of biological switch positions. LongPhase output phased genotypes for 60.6–78.4% of its heterozygous SV output records across platforms, depths and aligners. Input heterozygote counts, genotype changes and input-based fractions are retained in the source data. These SV yields measure output coverage; phase orientation was not evaluated against an independent SV truth set.

Supplementary Figure S3. Switch-error sensitivity and SV co-phasing. (a) Raw versus switch-cut corrected N50; the gray dotted line indicates equality. (b) N50 reduction (%) versus switch errors per 1,000 assessed pairs. (c) LongPhase phased heterozygous SV output records divided by all heterozygous SV output records, by depth and aligner. (d and e) Enlarged portions of panels A and B. SNP panels use the same Clair3 1.0.4 inputs and 1,905,464 common markers as Figure 5. Colors distinguish platforms. In panels A, B, D and E, circles denote LongPhase and squares WhatsHap; filled and open markers denote minimap2 and Winnowmap. In panel C, solid filled circles and dashed open circles denote minimap2 and Winnowmap. The SV panel describes output coverage rather than truth-validated phase orientation. Source tables retain input/output heterozygote counts and genotype changes. SNP metrics and denominators are provided in Supplementary Tables 14–15; SV co-phasing counts and both denominator definitions are provided in Supplementary Table 16. N50 reduction (%) = 100 × (raw N50 − corrected N50) / raw N50.

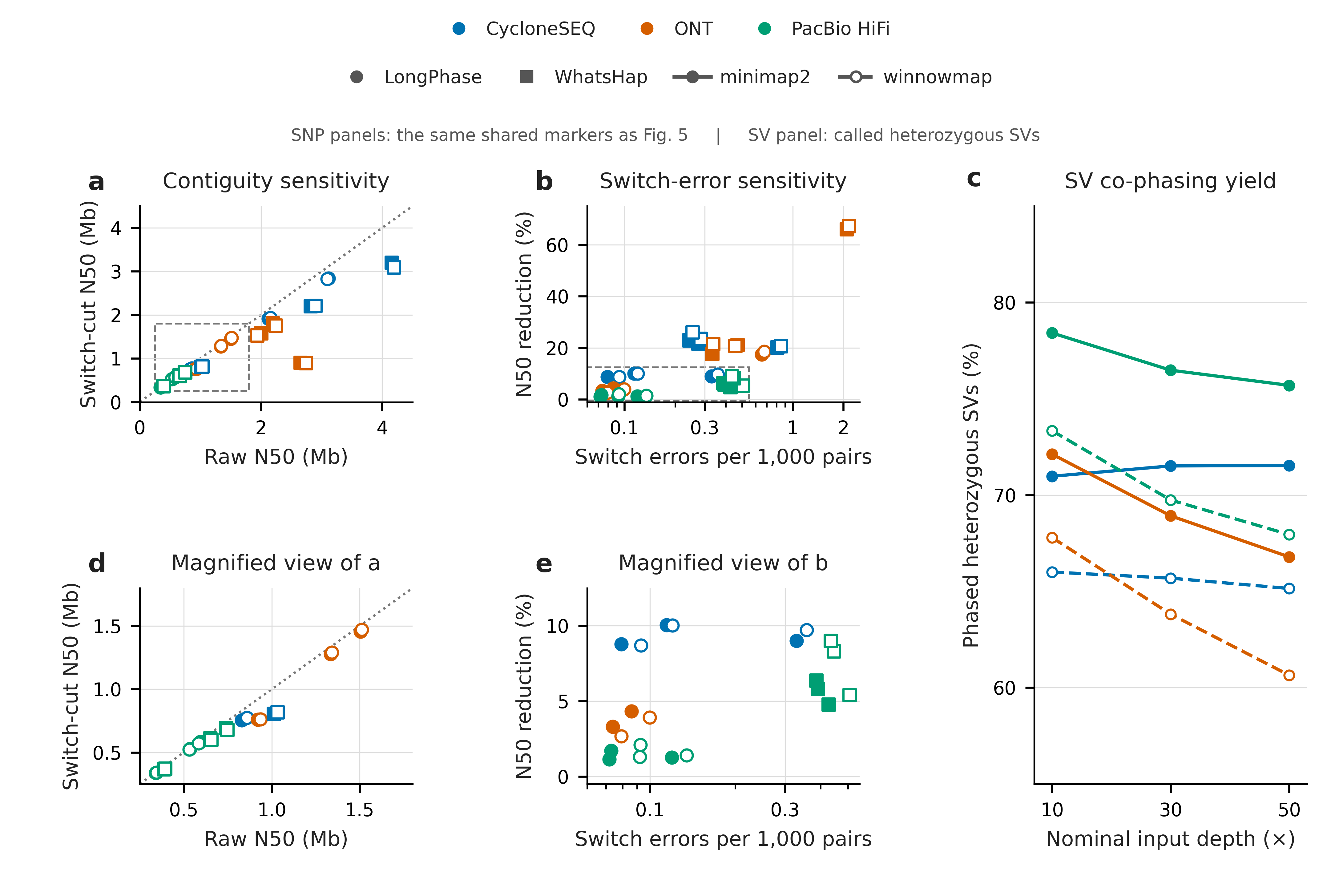

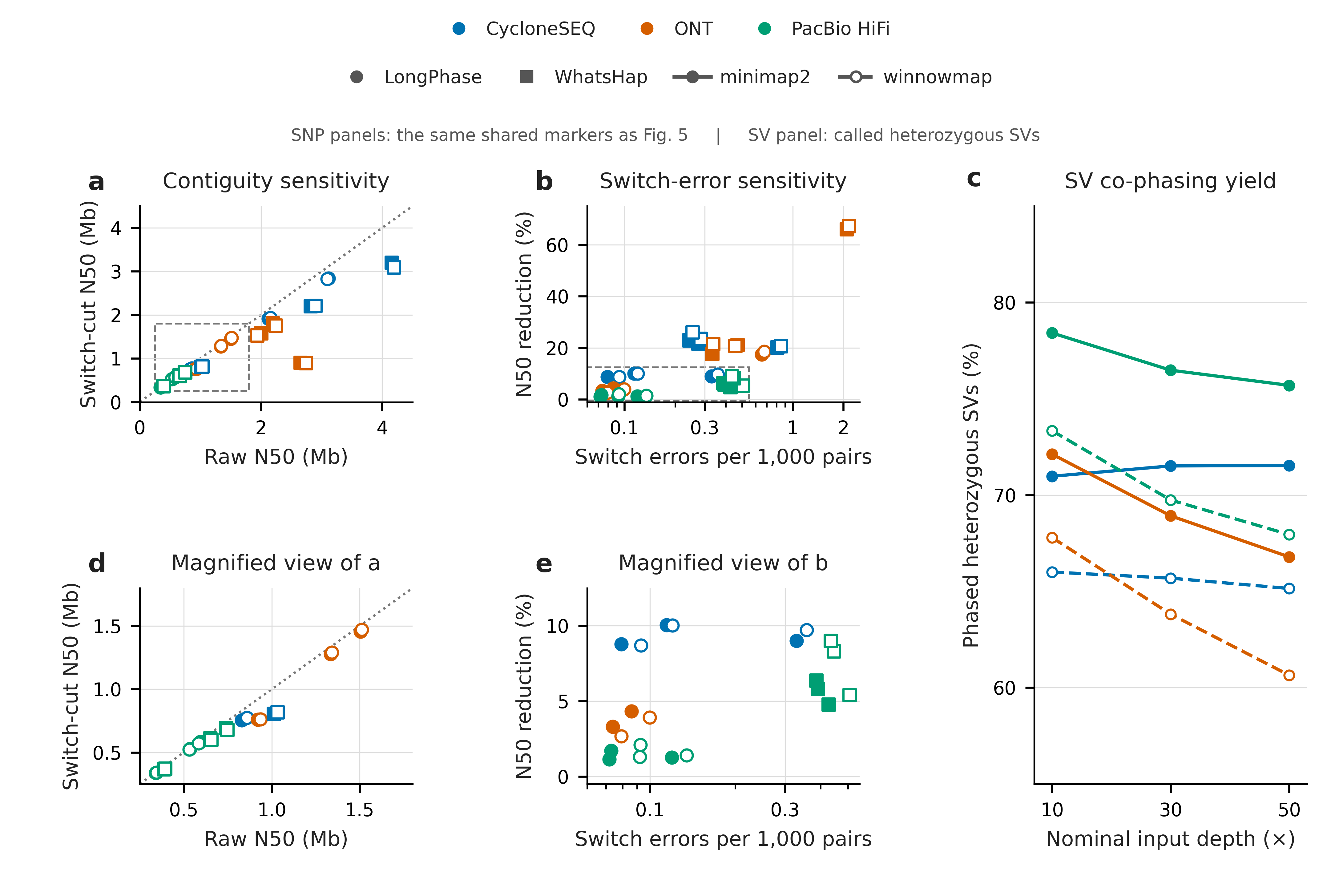

### Caller-specific CycloneSEQ depth response

The SV callers differed in the depth at which their refined F1 first fell within 0.005 of their own highest observed score. The selected points were 20× for sawfish, 35× for Sniffles2, 45× for SVDSS and 50× for cuteSV in the caller-specific supplementary analysis (Supplementary Figure S4). Joint depth comparisons show how early saturation for some callers can coexist with a greater shortfall for another caller at the same depth.

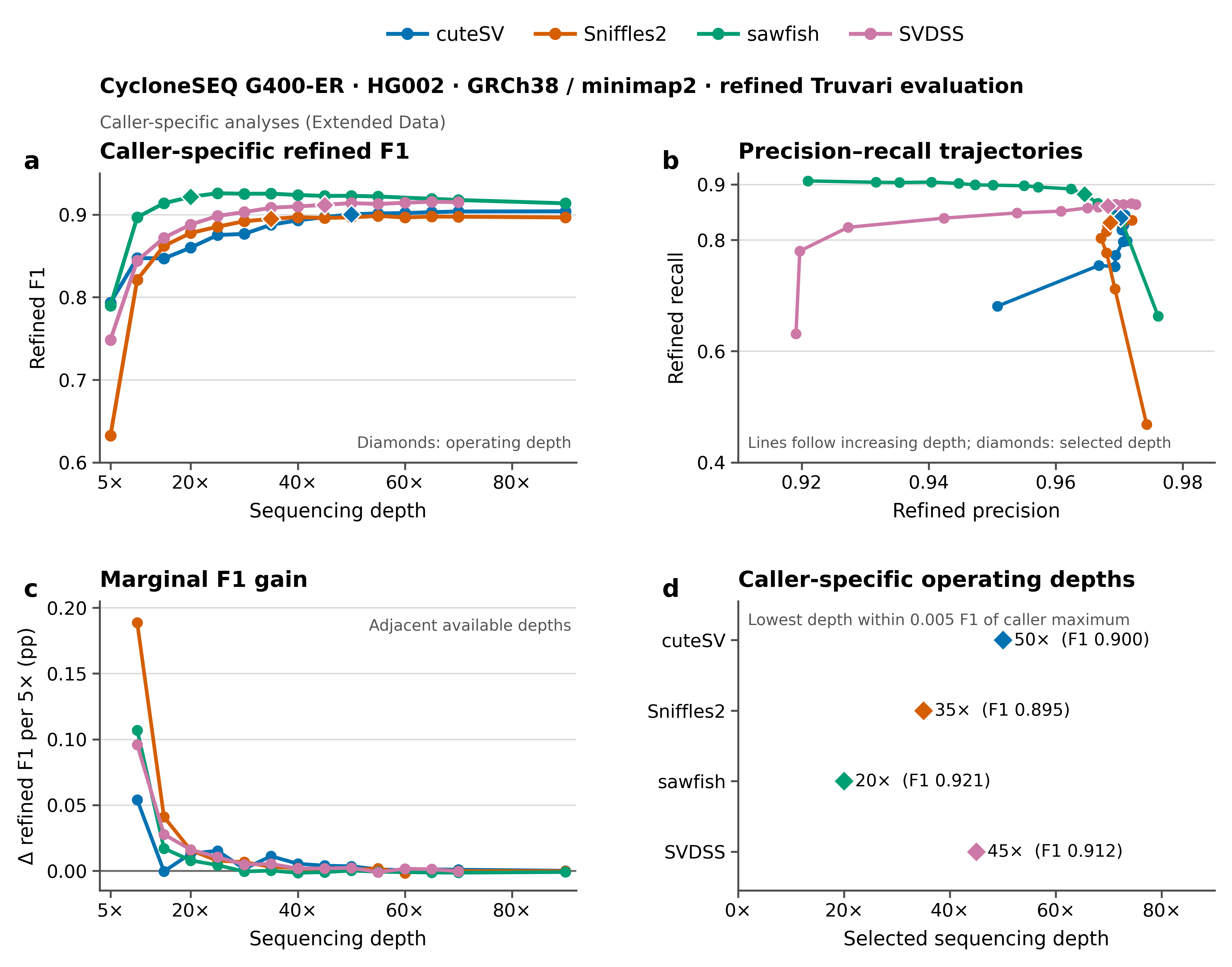

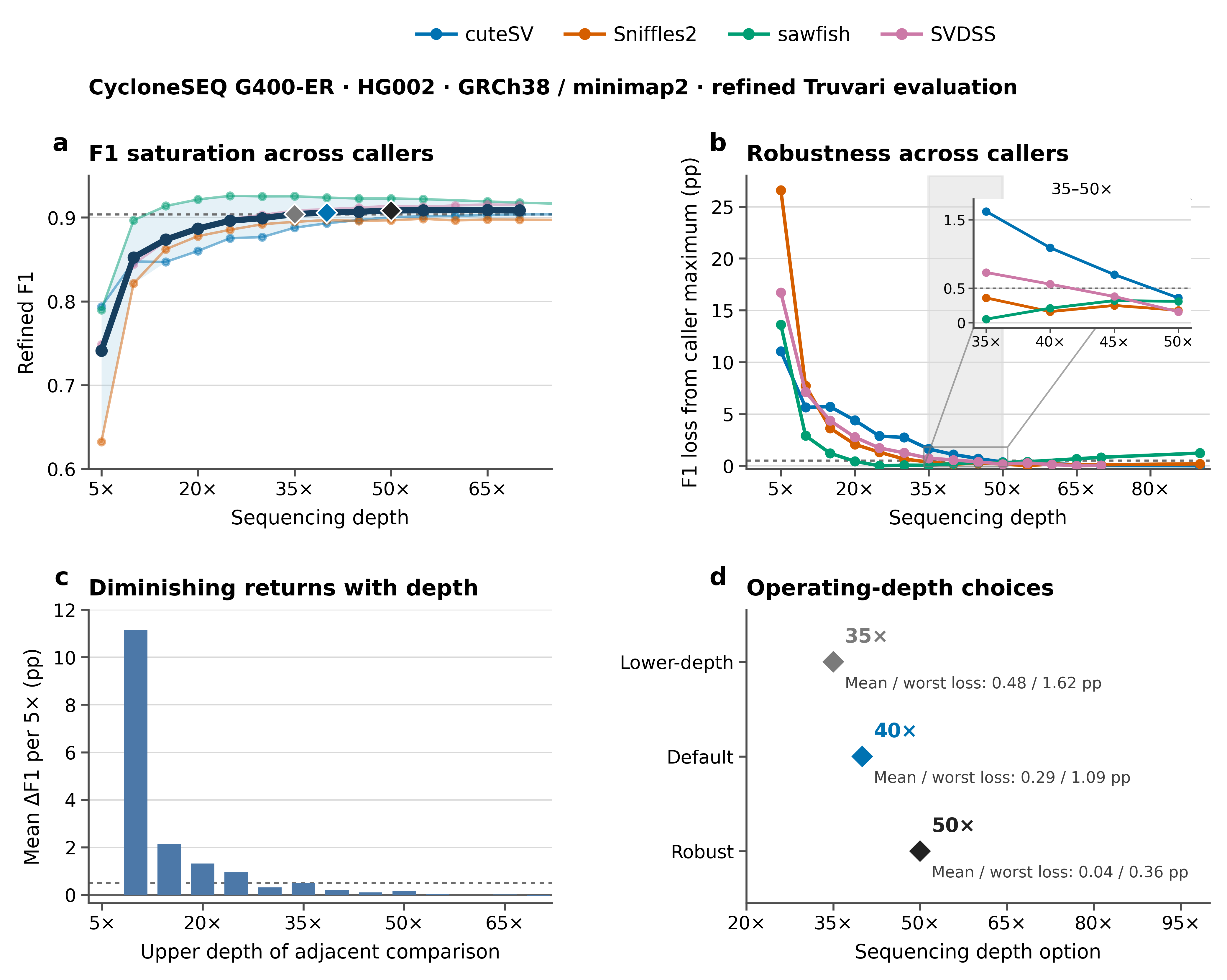

Supplementary Figure S4. Caller-specific CycloneSEQ depth response for structural variants. Results use HG002, GRCh38, minimap2 and Truvari refinement. (a) Caller-specific refined F1 across depths. (b) Precision and recall trajectories across the same depths. (c) Marginal changes between adjacent tested depths, scaled per 5×. (d) Shallowest tested depth within 0.005 F1 of each caller’s own maximum. Diamonds in panels a and b identify the depths selected in panel d. Complete precision/recall/F1 values, adjacent-depth gains and caller-specific selection diagnostics are provided in Supplementary Table 27 (Additional file 2, worksheet "Table 27", parts a–c).

Supplementary Table 1. Read length summaries

| **Platform** | **Depth (×)** | **metric** | **length (bp)** | **length kb** | **input reads** | **input bases** |
| --- | --- | --- | --- | --- | --- | --- |
| CycloneSEQ | 30 | Mean | 16193 | 16.193 | 5958447 | 96485205146 |
| CycloneSEQ | 30 | Median | 12557 | 12.557 | 5958447 | 96485205146 |
| CycloneSEQ | 30 | N50 | 25954 | 25.954 | 5958447 | 96485205146 |
| ONT | 30 | Mean | 18417.6 | 18.4176 | 5241466 | 96535332324 |
| ONT | 30 | Median | 17360 | 17.36 | 5241466 | 96535332324 |
| ONT | 30 | N50 | 29397 | 29.397 | 5241466 | 96535332324 |
| HiFi | 30 | Mean | 14016.6 | 14.0166 | 6886760 | 96528964258 |
| HiFi | 30 | Median | 14600 | 14.6 | 6886760 | 96528964258 |
| HiFi | 30 | N50 | 16771 | 16.771 | 6886760 | 96528964258 |

Supplementary Table 2. GRCh38 read concordance

| **Platform** | **evaluated reads** | **Read Q p10** | **Read Q median** | **Read Q p90** | **Pooled Q** | **error bases** | **callable columns** |
| --- | --- | --- | --- | --- | --- | --- | --- |
| CycloneSEQ | 5724921 | 14.478458 | 18.092305 | 20.083974 | 16.166301 | 2220278753 | 91841203674 |
| ONT | 4969554 | 14.141488 | 22.062202 | 25.819916 | 17.88211 | 1465899062 | 90015030946 |
| HiFi | 6694274 | 21.454263 | 26.124811 | 33.272312 | 23.742149 | 394576536 | 93399851992 |

Supplementary Table 3. Coverage and primary mapping

| **Platform** | **Depth (×)** | **Achieved depth (×)** | **coverage (%)** | **Covered ref. bp** | **mapping (%)** | **Primary mapped reads** | **input reads** |
| --- | --- | --- | --- | --- | --- | --- | --- |
| CycloneSEQ | 10 | 9.996792 | 92.645756 | 2980735371 | 99.686402 | 1980075 | 1986304 |
| CycloneSEQ | 30 | 29.989059 | 93.333515 | 3002862963 | 99.686311 | 5939756 | 5958447 |
| CycloneSEQ | 50 | 49.978087 | 93.554064 | 3009958784 | 99.689315 | 9896587 | 9927430 |
| ONT | 10 | 10.002277 | 92.497452 | 2975963931 | 98.323783 | 1717393 | 1746671 |
| ONT | 30 | 30.004639 | 93.15249 | 2997038768 | 98.335676 | 5154231 | 5241466 |
| ONT | 50 | 47.767536 | 93.327594 | 3002672465 | 98.3419 | 8207853 | 8346242 |
| HiFi | 10 | 10.002291 | 92.496771 | 2975942026 | 99.996821 | 2296414 | 2296487 |
| HiFi | 30 | 30.00266 | 93.121096 | 2996028701 | 99.996704 | 6886533 | 6886760 |
| HiFi | 50 | 49.993158 | 93.298402 | 3001733260 | 99.996645 | 11475530 | 11475915 |

**Supplementary Table 4. Read length–quality density bins across sequencing platforms.**
Full bin-level data for CycloneSEQ, ONT and HiFi are provided in Additional file 2, worksheet "Table 4".

Supplementary Table 5. Small variant precision recall and F1

| **Platform** | **Aligner** | **Depth (×)** | **Variant** | **precision** | **recall** | **f1** | **truth tp** | **truth fn** | **query tp** | **query fp** |
| --- | --- | --- | --- | --- | --- | --- | --- | --- | --- | --- |
| CycloneSEQ | minimap2 | 30 | INDEL | 0.778827 | 0.500224 | 0.609183 | 459546 | 459135 | 466703 | 132535 |
| CycloneSEQ | minimap2 | 30 | SNV | 0.966967 | 0.950057 | 0.958437 | 3475718 | 182714 | 3468654 | 118495 |
| CycloneSEQ | minimap2 | 10 | INDEL | 0.729228 | 0.378309 | 0.498175 | 347513 | 571083 | 352250 | 130795 |
| CycloneSEQ | minimap2 | 10 | SNV | 0.948059 | 0.924486 | 0.936124 | 3381750 | 276227 | 3376255 | 184975 |
| CycloneSEQ | minimap2 | 50 | INDEL | 0.778157 | 0.545196 | 0.641171 | 500862 | 417821 | 508360 | 144927 |
| CycloneSEQ | minimap2 | 50 | SNV | 0.968564 | 0.951908 | 0.960164 | 3482506 | 175943 | 3474998 | 112785 |
| CycloneSEQ | winnowmap | 30 | INDEL | 0.778291 | 0.500167 | 0.608977 | 459493 | 459186 | 466809 | 132978 |
| CycloneSEQ | winnowmap | 30 | SNV | 0.966976 | 0.95106 | 0.958952 | 3479386 | 179042 | 3472324 | 118585 |
| CycloneSEQ | winnowmap | 10 | INDEL | 0.727502 | 0.378521 | 0.497955 | 347743 | 570947 | 352517 | 132041 |
| CycloneSEQ | winnowmap | 10 | SNV | 0.947442 | 0.925529 | 0.936357 | 3386015 | 272450 | 3380641 | 187538 |
| CycloneSEQ | winnowmap | 50 | INDEL | 0.777537 | 0.544532 | 0.640502 | 500252 | 418430 | 507848 | 145302 |
| CycloneSEQ | winnowmap | 50 | SNV | 0.968496 | 0.952504 | 0.960433 | 3484681 | 173762 | 3477096 | 113106 |
| HiFi | minimap2 | 30 | INDEL | 0.916905 | 0.886838 | 0.901621 | 814684 | 103955 | 815285 | 73886 |
| HiFi | minimap2 | 30 | SNV | 0.971867 | 0.954961 | 0.96334 | 3493521 | 164765 | 3501301 | 101354 |
| HiFi | minimap2 | 10 | INDEL | 0.868801 | 0.763282 | 0.81263 | 701210 | 217467 | 701063 | 105869 |
| HiFi | minimap2 | 10 | SNV | 0.966336 | 0.936029 | 0.950941 | 3424389 | 234033 | 3430706 | 119515 |
| HiFi | minimap2 | 50 | INDEL | 0.927727 | 0.904785 | 0.916112 | 831183 | 87470 | 831832 | 64802 |
| HiFi | minimap2 | 50 | SNV | 0.972132 | 0.956274 | 0.964138 | 3498364 | 159965 | 3506163 | 100511 |
| HiFi | winnowmap | 30 | INDEL | 0.910913 | 0.886866 | 0.898729 | 814731 | 103932 | 833399 | 81506 |
| HiFi | winnowmap | 30 | SNV | 0.971175 | 0.954895 | 0.962967 | 3493351 | 165009 | 3480657 | 103306 |
| HiFi | winnowmap | 10 | INDEL | 0.861581 | 0.764829 | 0.810327 | 702637 | 216048 | 717172 | 115219 |
| HiFi | winnowmap | 10 | SNV | 0.965401 | 0.936978 | 0.950977 | 3427884 | 230563 | 3417577 | 122483 |
| HiFi | winnowmap | 50 | INDEL | 0.921738 | 0.904803 | 0.913192 | 831205 | 87454 | 850166 | 72185 |
| HiFi | winnowmap | 50 | SNV | 0.971528 | 0.956152 | 0.963779 | 3497953 | 160412 | 3485013 | 102132 |
| ONT | minimap2 | 10 | INDEL | 0.574199 | 0.59141 | 0.582677 | 543308 | 375358 | 555984 | 412293 |
| ONT | minimap2 | 10 | SNV | 0.935482 | 0.934478 | 0.93498 | 3418695 | 239707 | 3409782 | 235163 |
| ONT | minimap2 | 30 | INDEL | 0.783996 | 0.684312 | 0.73077 | 628646 | 290008 | 642304 | 176965 |
| ONT | minimap2 | 30 | SNV | 0.968094 | 0.953226 | 0.960602 | 3487250 | 171118 | 3476828 | 114587 |
| ONT | minimap2 | 50 | INDEL | 0.819341 | 0.708393 | 0.759838 | 650778 | 267890 | 664043 | 146417 |
| ONT | minimap2 | 50 | SNV | 0.970007 | 0.953712 | 0.96179 | 3489061 | 169339 | 3478497 | 107558 |
| ONT | winnowmap | 10 | INDEL | 0.573828 | 0.592048 | 0.582795 | 543891 | 374770 | 556965 | 413648 |
| ONT | winnowmap | 10 | SNV | 0.934355 | 0.935191 | 0.934773 | 3421294 | 237098 | 3412252 | 239733 |
| ONT | winnowmap | 30 | INDEL | 0.783252 | 0.684355 | 0.730471 | 628697 | 289974 | 642534 | 177807 |
| ONT | winnowmap | 30 | SNV | 0.967709 | 0.954169 | 0.960891 | 3490732 | 167669 | 3480107 | 116127 |
| ONT | winnowmap | 50 | INDEL | 0.818075 | 0.710233 | 0.760349 | 652469 | 266200 | 666165 | 148143 |
| ONT | winnowmap | 50 | SNV | 0.969677 | 0.954772 | 0.962167 | 3492943 | 165462 | 3482101 | 108889 |

Supplementary Table 6. GIAB v5.0q raw SV metrics

| **Platform** | **Depth (×)** | **caller** | **precision** | **recall** | **f1** |
| --- | --- | --- | --- | --- | --- |
| CycloneSEQ | 10 | cuteSV | 0.92238 | 0.640619 | 0.756103 |
| CycloneSEQ | 30 | cuteSV | 0.927075 | 0.683816 | 0.787078 |
| CycloneSEQ | 50 | cuteSV | 0.926579 | 0.719086 | 0.809751 |
| ONT | 10 | cuteSV | 0.920655 | 0.685388 | 0.785789 |
| ONT | 30 | cuteSV | 0.924833 | 0.724781 | 0.812677 |
| ONT | 50 | cuteSV | 0.922745 | 0.757065 | 0.831735 |
| HiFi | 10 | cuteSV | 0.941817 | 0.653522 | 0.77162 |
| HiFi | 30 | cuteSV | 0.941349 | 0.686321 | 0.793856 |
| HiFi | 50 | cuteSV | 0.938043 | 0.754482 | 0.836309 |
| CycloneSEQ | 10 | Sniffles2 | 0.926705 | 0.596164 | 0.725562 |
| CycloneSEQ | 30 | Sniffles2 | 0.923658 | 0.711045 | 0.803525 |
| CycloneSEQ | 50 | Sniffles2 | 0.925299 | 0.717588 | 0.808313 |
| ONT | 10 | Sniffles2 | 0.926301 | 0.664533 | 0.77388 |
| ONT | 30 | Sniffles2 | 0.922248 | 0.758289 | 0.83227 |
| ONT | 50 | Sniffles2 | 0.922495 | 0.762193 | 0.834717 |
| HiFi | 10 | Sniffles2 | 0.947876 | 0.628852 | 0.75609 |
| HiFi | 30 | Sniffles2 | 0.941881 | 0.75074 | 0.835518 |
| HiFi | 50 | Sniffles2 | 0.941016 | 0.761304 | 0.841674 |
| CycloneSEQ | 10 | sawfish | 0.922128 | 0.686226 | 0.786877 |
| CycloneSEQ | 30 | sawfish | 0.900805 | 0.749563 | 0.818254 |
| CycloneSEQ | 50 | sawfish | 0.886127 | 0.757848 | 0.816983 |
| ONT | 10 | sawfish | 0.922951 | 0.720868 | 0.809488 |
| ONT | 30 | sawfish | 0.912196 | 0.761981 | 0.83035 |
| ONT | 50 | sawfish | 0.90667 | 0.767126 | 0.831081 |
| HiFi | 10 | sawfish | 0.92507 | 0.706903 | 0.801404 |
| HiFi | 30 | sawfish | 0.913739 | 0.753031 | 0.825637 |
| HiFi | 50 | sawfish | 0.908126 | 0.758368 | 0.826518 |
| CycloneSEQ | 10 | SVDSS | 0.858042 | 0.678877 | 0.758017 |
| CycloneSEQ | 30 | SVDSS | 0.904132 | 0.757044 | 0.824076 |
| CycloneSEQ | 50 | SVDSS | 0.908857 | 0.766886 | 0.831857 |
| ONT | 10 | SVDSS | 0.921609 | 0.733452 | 0.816835 |
| ONT | 30 | SVDSS | 0.927626 | 0.776301 | 0.845244 |
| ONT | 50 | SVDSS | 0.929449 | 0.77957 | 0.847937 |
| HiFi | 10 | SVDSS | 0.95279 | 0.690069 | 0.800423 |
| HiFi | 30 | SVDSS | 0.945301 | 0.768556 | 0.847815 |
| HiFi | 50 | SVDSS | 0.945166 | 0.779002 | 0.854077 |

Supplementary Table 7. GIAB v5.0q refined SV metrics

| **Platform** | **Depth (×)** | **caller** | **precision** | **recall** | **f1** |
| --- | --- | --- | --- | --- | --- |
| CycloneSEQ | 10 | cuteSV | 0.966951 | 0.754539 | 0.847641 |
| CycloneSEQ | 30 | cuteSV | 0.971227 | 0.799972 | 0.87732 |
| CycloneSEQ | 50 | cuteSV | 0.970159 | 0.839863 | 0.900322 |
| ONT | 10 | cuteSV | 0.971286 | 0.800277 | 0.877528 |
| ONT | 30 | cuteSV | 0.972237 | 0.833653 | 0.897627 |
| ONT | 50 | cuteSV | 0.973382 | 0.865735 | 0.916408 |
| HiFi | 10 | cuteSV | 0.978518 | 0.756522 | 0.853318 |
| HiFi | 30 | cuteSV | 0.978234 | 0.788165 | 0.872973 |
| HiFi | 50 | cuteSV | 0.978315 | 0.858886 | 0.914719 |
| CycloneSEQ | 10 | Sniffles2 | 0.969187 | 0.712095 | 0.820984 |
| CycloneSEQ | 30 | Sniffles2 | 0.968025 | 0.827268 | 0.892129 |
| CycloneSEQ | 50 | Sniffles2 | 0.969947 | 0.83363 | 0.896637 |
| ONT | 10 | Sniffles2 | 0.973671 | 0.779046 | 0.865553 |
| ONT | 30 | Sniffles2 | 0.973556 | 0.865946 | 0.916603 |
| ONT | 50 | Sniffles2 | 0.973256 | 0.873039 | 0.920428 |
| HiFi | 10 | Sniffles2 | 0.979829 | 0.729683 | 0.836454 |
| HiFi | 30 | Sniffles2 | 0.980594 | 0.857861 | 0.915131 |
| HiFi | 50 | Sniffles2 | 0.979268 | 0.865996 | 0.919156 |
| CycloneSEQ | 10 | sawfish | 0.970332 | 0.83344 | 0.896692 |
| CycloneSEQ | 30 | sawfish | 0.957278 | 0.89572 | 0.925476 |
| CycloneSEQ | 50 | sawfish | 0.944634 | 0.901648 | 0.922641 |
| ONT | 10 | sawfish | 0.975752 | 0.866367 | 0.917812 |
| ONT | 30 | sawfish | 0.969715 | 0.899979 | 0.933546 |
| ONT | 50 | sawfish | 0.966045 | 0.903489 | 0.933721 |
| HiFi | 10 | sawfish | 0.977953 | 0.846787 | 0.907656 |
| HiFi | 30 | sawfish | 0.971076 | 0.889725 | 0.928622 |
| HiFi | 50 | sawfish | 0.966554 | 0.892156 | 0.927866 |
| CycloneSEQ | 10 | SVDSS | 0.919672 | 0.780423 | 0.844345 |
| CycloneSEQ | 30 | SVDSS | 0.960867 | 0.851483 | 0.902874 |
| CycloneSEQ | 50 | SVDSS | 0.969442 | 0.864381 | 0.913902 |
| ONT | 10 | SVDSS | 0.971511 | 0.828886 | 0.894549 |
| ONT | 30 | SVDSS | 0.978418 | 0.868929 | 0.920429 |
| ONT | 50 | SVDSS | 0.980162 | 0.872731 | 0.923332 |
| HiFi | 10 | SVDSS | 0.985721 | 0.773104 | 0.866561 |
| HiFi | 30 | SVDSS | 0.985791 | 0.856244 | 0.916462 |
| HiFi | 50 | SVDSS | 0.985868 | 0.866406 | 0.922285 |

Supplementary Table 8. CMRG SV v0.01 raw SV metrics

| **Platform** | **Depth (×)** | **caller** | **precision** | **recall** | **f1** |
| --- | --- | --- | --- | --- | --- |
| CycloneSEQ | 10 | cuteSV | 0.8837 | 0.7005 | 0.7815 |
| CycloneSEQ | 30 | cuteSV | 0.9153 | 0.7465 | 0.8223 |
| CycloneSEQ | 50 | cuteSV | 0.9162 | 0.7558 | 0.8283 |
| ONT | 10 | cuteSV | 0.9156 | 0.6498 | 0.7601 |
| ONT | 30 | cuteSV | 0.9198 | 0.6866 | 0.7863 |
| ONT | 50 | cuteSV | 0.9261 | 0.7512 | 0.8295 |
| HiFi | 10 | cuteSV | 0.9328 | 0.576 | 0.7123 |
| HiFi | 30 | cuteSV | 0.9412 | 0.5899 | 0.7252 |
| HiFi | 50 | cuteSV | 0.9422 | 0.7512 | 0.8359 |
| CycloneSEQ | 10 | Sniffles2 | 0.908 | 0.682 | 0.7789 |
| CycloneSEQ | 30 | Sniffles2 | 0.9198 | 0.7926 | 0.8515 |
| CycloneSEQ | 50 | Sniffles2 | 0.9211 | 0.8065 | 0.86 |
| ONT | 10 | Sniffles2 | 0.9167 | 0.659 | 0.7668 |
| ONT | 30 | Sniffles2 | 0.9243 | 0.788 | 0.8507 |
| ONT | 50 | Sniffles2 | 0.9301 | 0.7972 | 0.8586 |
| HiFi | 10 | Sniffles2 | 0.9318 | 0.5668 | 0.7049 |
| HiFi | 30 | Sniffles2 | 0.9382 | 0.7696 | 0.8456 |
| HiFi | 50 | Sniffles2 | 0.9441 | 0.7788 | 0.8535 |
| CycloneSEQ | 10 | sawfish | 0.9882 | 0.7742 | 0.8682 |
| CycloneSEQ | 30 | sawfish | 0.962 | 0.8157 | 0.8828 |
| CycloneSEQ | 50 | sawfish | 0.9474 | 0.8295 | 0.8845 |
| ONT | 10 | sawfish | 1 | 0.7972 | 0.8872 |
| ONT | 30 | sawfish | 1 | 0.8433 | 0.915 |
| ONT | 50 | sawfish | 0.9947 | 0.8571 | 0.9208 |
| HiFi | 10 | sawfish | 1 | 0.7281 | 0.8427 |
| HiFi | 30 | sawfish | 1 | 0.8111 | 0.8957 |
| HiFi | 50 | sawfish | 0.9889 | 0.8203 | 0.8967 |
| CycloneSEQ | 10 | SVDSS | 0.8483 | 0.6959 | 0.7646 |
| CycloneSEQ | 30 | SVDSS | 0.8522 | 0.7972 | 0.8238 |
| CycloneSEQ | 50 | SVDSS | 0.8647 | 0.8249 | 0.8443 |
| ONT | 10 | SVDSS | 0.9116 | 0.7604 | 0.8291 |
| ONT | 30 | SVDSS | 0.8769 | 0.788 | 0.8301 |
| ONT | 50 | SVDSS | 0.8719 | 0.8157 | 0.8429 |
| HiFi | 10 | SVDSS | 0.96 | 0.6636 | 0.7847 |
| HiFi | 30 | SVDSS | 0.96 | 0.7742 | 0.8571 |
| HiFi | 50 | SVDSS | 0.9548 | 0.7788 | 0.8579 |

Supplementary Table 9. SV box summary statistics

| **benchmark** | **evaluation** | **Platform** | **Depth (×)** | **callers n** | **Min F1** | **Q1 F1** | **Median F1** | **Q3 F1** | **Max F1** |
| --- | --- | --- | --- | --- | --- | --- | --- | --- | --- |
| CMRG | raw | CycloneSEQ | 10 | 4 | 0.7646 | 0.775325 | 0.7802 | 0.803175 | 0.8682 |
| CMRG | raw | CycloneSEQ | 30 | 4 | 0.8223 | 0.823425 | 0.83765 | 0.859325 | 0.8828 |
| CMRG | raw | CycloneSEQ | 50 | 4 | 0.8283 | 0.8403 | 0.85215 | 0.866125 | 0.8845 |
| CMRG | raw | HiFi | 10 | 4 | 0.7049 | 0.71045 | 0.7485 | 0.7992 | 0.8427 |
| CMRG | raw | HiFi | 30 | 4 | 0.7252 | 0.8155 | 0.85135 | 0.86675 | 0.8957 |
| CMRG | raw | HiFi | 50 | 4 | 0.8359 | 0.8491 | 0.8557 | 0.8676 | 0.8967 |
| CMRG | raw | ONT | 10 | 4 | 0.7601 | 0.765125 | 0.79795 | 0.843625 | 0.8872 |
| CMRG | raw | ONT | 30 | 4 | 0.7863 | 0.81915 | 0.8404 | 0.866775 | 0.915 |
| CMRG | raw | ONT | 50 | 4 | 0.8295 | 0.83955 | 0.85075 | 0.87415 | 0.9208 |
| GIAB v5.0q | raw | CycloneSEQ | 10 | 4 | 0.725562 | 0.748468 | 0.75706 | 0.765232 | 0.786877 |
| GIAB v5.0q | raw | CycloneSEQ | 30 | 4 | 0.787078 | 0.799413 | 0.81089 | 0.81971 | 0.824076 |
| GIAB v5.0q | raw | CycloneSEQ | 50 | 4 | 0.808313 | 0.809392 | 0.813367 | 0.820701 | 0.831857 |
| GIAB v5.0q | raw | HiFi | 10 | 4 | 0.75609 | 0.767737 | 0.786021 | 0.800668 | 0.801404 |
| GIAB v5.0q | raw | HiFi | 30 | 4 | 0.793856 | 0.817692 | 0.830577 | 0.838592 | 0.847815 |
| GIAB v5.0q | raw | HiFi | 50 | 4 | 0.826518 | 0.833861 | 0.838992 | 0.844775 | 0.854077 |
| GIAB v5.0q | raw | ONT | 10 | 4 | 0.77388 | 0.782812 | 0.797638 | 0.811325 | 0.816835 |
| GIAB v5.0q | raw | ONT | 30 | 4 | 0.812677 | 0.825932 | 0.83131 | 0.835514 | 0.845244 |
| GIAB v5.0q | raw | ONT | 50 | 4 | 0.831081 | 0.831571 | 0.833226 | 0.838022 | 0.847937 |
| GIAB v5.0q | refined | CycloneSEQ | 10 | 4 | 0.820984 | 0.838505 | 0.845993 | 0.859904 | 0.896692 |
| GIAB v5.0q | refined | CycloneSEQ | 30 | 4 | 0.87732 | 0.888427 | 0.897501 | 0.908524 | 0.925476 |
| GIAB v5.0q | refined | CycloneSEQ | 50 | 4 | 0.896637 | 0.899401 | 0.907112 | 0.916087 | 0.922641 |
| GIAB v5.0q | refined | HiFi | 10 | 4 | 0.836454 | 0.849102 | 0.85994 | 0.876835 | 0.907656 |
| GIAB v5.0q | refined | HiFi | 30 | 4 | 0.872973 | 0.904591 | 0.915797 | 0.919502 | 0.928622 |
| GIAB v5.0q | refined | HiFi | 50 | 4 | 0.914719 | 0.918047 | 0.920721 | 0.92368 | 0.927866 |
| GIAB v5.0q | refined | ONT | 10 | 4 | 0.865553 | 0.874534 | 0.886038 | 0.900365 | 0.917812 |
| GIAB v5.0q | refined | ONT | 30 | 4 | 0.897627 | 0.911859 | 0.918516 | 0.923708 | 0.933546 |
| GIAB v5.0q | refined | ONT | 50 | 4 | 0.916408 | 0.919423 | 0.92188 | 0.925929 | 0.933721 |

Supplementary Table 10. STR length agreement

| **Platform** | **Aligner** | **Depth (×)** | **total loci** | **call rate** | **median support** | **non ref rate** | **exact vs hifi30** | **within5 vs hifi30** |
| --- | --- | --- | --- | --- | --- | --- | --- | --- |
| CycloneSEQ | minimap2 | 30 | 171146 | 0.998 | 30 | 0.734 | 0.63 | 0.986 |
| ONT | minimap2 | 30 | 171146 | 0.998 | 29 | 0.644 | 0.854 | 0.994 |
| HiFi | minimap2 | 30 | 171146 | 0.997 | 31 | 0.601 | 1 | 1 |

Supplementary Table 11. MEI family counts and proportions

| **Platform** | **Aligner** | **Depth (×)** | **family** | **calls** | **total calls** | **family (%)** |
| --- | --- | --- | --- | --- | --- | --- |
| CycloneSEQ | minimap2 | 30 | ALU | 1639 | 2001 | 81.909045 |
| CycloneSEQ | minimap2 | 30 | LINE1 | 226 | 2001 | 11.294353 |
| CycloneSEQ | minimap2 | 30 | SVA | 128 | 2001 | 6.396802 |
| CycloneSEQ | minimap2 | 30 | HERV | 8 | 2001 | 0.3998 |
| ONT | minimap2 | 30 | ALU | 1635 | 2005 | 81.546135 |
| ONT | minimap2 | 30 | LINE1 | 220 | 2005 | 10.972569 |
| ONT | minimap2 | 30 | SVA | 142 | 2005 | 7.082294 |
| ONT | minimap2 | 30 | HERV | 8 | 2005 | 0.399002 |
| HiFi | minimap2 | 30 | ALU | 1609 | 1962 | 82.008155 |
| HiFi | minimap2 | 30 | LINE1 | 216 | 1962 | 11.009174 |
| HiFi | minimap2 | 30 | SVA | 130 | 1962 | 6.625892 |
| HiFi | minimap2 | 30 | HERV | 7 | 1962 | 0.356779 |

Supplementary Table 12. Mosaic SV type counts

| **Platform** | **Aligner** | **Depth (×)** | **total calls** | **DEL** | **INS** | **DUP** | **INV** | **BND** |
| --- | --- | --- | --- | --- | --- | --- | --- | --- |
| CycloneSEQ | minimap2 | 30 | 3357 | 1583 | 1402 | 94 | 27 | 251 |
| CycloneSEQ | winnowmap | 30 | 4098 | 1853 | 1788 | 78 | 45 | 334 |
| ONT | minimap2 | 30 | 2477 | 934 | 1189 | 76 | 19 | 259 |
| ONT | winnowmap | 30 | 3620 | 1442 | 1747 | 71 | 29 | 331 |
| HiFi | minimap2 | 30 | 1185 | 312 | 696 | 41 | 11 | 125 |
| HiFi | winnowmap | 30 | 1933 | 608 | 1026 | 62 | 20 | 217 |

Supplementary Table 13. Mosaic VAF bin counts and proportions

| **Platform** | **Aligner** | **Depth (×)** | **VAF bin** | **calls** | **total calls** | **bin (%)** |
| --- | --- | --- | --- | --- | --- | --- |
| CycloneSEQ | minimap2 | 30 | 5–10% | 1442 | 3357 | 42.955019 |
| CycloneSEQ | minimap2 | 30 | 10–20% | 1915 | 3357 | 57.044981 |
| ONT | minimap2 | 30 | 5–10% | 1101 | 2477 | 44.44893 |
| ONT | minimap2 | 30 | 10–20% | 1376 | 2477 | 55.55107 |
| HiFi | minimap2 | 30 | 5–10% | 423 | 1185 | 35.696203 |
| HiFi | minimap2 | 30 | 10–20% | 762 | 1185 | 64.303797 |

Supplementary Table 14. SNP phasing metrics

| **method** | **Platform** | **Aligner** | **Depth (×)** | **Raw N50 (Mb)** | **Corrected N50 (Mb)** | **Switch errors / 1,000 pairs** | **Hamming error (%)** |
| --- | --- | --- | --- | --- | --- | --- | --- |
| LongPhase | CycloneSEQ | minimap2 | 10 | 0.828765 | 0.7541 | 0.32885 | 3.473985 |
| LongPhase | CycloneSEQ | minimap2 | 30 | 2.123702 | 1.910236 | 0.114622 | 3.402685 |
| LongPhase | CycloneSEQ | minimap2 | 50 | 3.116685 | 2.842836 | 0.079251 | 2.905544 |
| LongPhase | CycloneSEQ | winnowmap | 10 | 0.858482 | 0.774952 | 0.357628 | 4.170475 |
| LongPhase | CycloneSEQ | winnowmap | 30 | 2.153639 | 1.937649 | 0.120017 | 3.184199 |
| LongPhase | CycloneSEQ | winnowmap | 50 | 3.091807 | 2.823019 | 0.093126 | 4.022179 |
| LongPhase | ONT | minimap2 | 10 | 0.919812 | 0.759174 | 0.65326 | 6.016036 |
| LongPhase | ONT | minimap2 | 30 | 1.335442 | 1.27764 | 0.086007 | 1.43151 |
| LongPhase | ONT | minimap2 | 50 | 1.505423 | 1.455555 | 0.073871 | 1.25502 |
| LongPhase | ONT | winnowmap | 10 | 0.935264 | 0.761528 | 0.675626 | 6.75872 |
| LongPhase | ONT | winnowmap | 30 | 1.34249 | 1.289874 | 0.099789 | 1.473047 |
| LongPhase | ONT | winnowmap | 50 | 1.512555 | 1.472055 | 0.079248 | 1.241117 |
| LongPhase | HiFi | minimap2 | 10 | 0.341671 | 0.337378 | 0.119325 | 0.453686 |
| LongPhase | HiFi | minimap2 | 30 | 0.535216 | 0.529074 | 0.071915 | 0.449926 |
| LongPhase | HiFi | minimap2 | 50 | 0.594711 | 0.584471 | 0.072946 | 0.567748 |
| LongPhase | HiFi | winnowmap | 10 | 0.344451 | 0.339581 | 0.134776 | 0.523636 |
| LongPhase | HiFi | winnowmap | 30 | 0.531175 | 0.524217 | 0.092087 | 0.556654 |
| LongPhase | HiFi | winnowmap | 50 | 0.585042 | 0.572764 | 0.092609 | 0.636744 |
| WhatsHap | CycloneSEQ | minimap2 | 10 | 1.011041 | 0.807124 | 0.806812 | 7.08433 |
| WhatsHap | CycloneSEQ | minimap2 | 30 | 2.817367 | 2.206159 | 0.274212 | 7.475582 |
| WhatsHap | CycloneSEQ | minimap2 | 50 | 4.156712 | 3.201766 | 0.242611 | 8.240129 |
| WhatsHap | CycloneSEQ | winnowmap | 10 | 1.032852 | 0.818974 | 0.84834 | 7.256558 |
| WhatsHap | CycloneSEQ | winnowmap | 30 | 2.894116 | 2.212788 | 0.282616 | 7.340358 |
| WhatsHap | CycloneSEQ | winnowmap | 50 | 4.189585 | 3.096006 | 0.253115 | 9.531529 |
| WhatsHap | ONT | minimap2 | 10 | 2.65174 | 0.901047 | 2.088786 | 22.295251 |
| WhatsHap | ONT | minimap2 | 30 | 2.002255 | 1.578814 | 0.468229 | 7.5877 |
| WhatsHap | ONT | minimap2 | 50 | 2.197287 | 1.808055 | 0.332075 | 5.902365 |
| WhatsHap | ONT | winnowmap | 10 | 2.737588 | 0.896196 | 2.152286 | 22.222257 |
| WhatsHap | ONT | winnowmap | 30 | 1.936705 | 1.533884 | 0.45457 | 7.890488 |
| WhatsHap | ONT | winnowmap | 50 | 2.238631 | 1.757689 | 0.336803 | 6.911153 |
| WhatsHap | HiFi | minimap2 | 10 | 0.386565 | 0.368091 | 0.426527 | 1.47606 |
| WhatsHap | HiFi | minimap2 | 30 | 0.648245 | 0.610503 | 0.391364 | 1.620383 |
| WhatsHap | HiFi | minimap2 | 50 | 0.740393 | 0.693189 | 0.385797 | 2.256095 |
| WhatsHap | HiFi | winnowmap | 10 | 0.393087 | 0.371801 | 0.505855 | 1.760727 |
| WhatsHap | HiFi | winnowmap | 30 | 0.655562 | 0.601024 | 0.445675 | 2.273175 |
| WhatsHap | HiFi | winnowmap | 50 | 0.747738 | 0.680432 | 0.434794 | 2.835205 |

Supplementary Table 15. Phasing counts and inputs

| **method** | **Platform** | **Aligner** | **Depth (×)** | **assessed markers** | **assessed pairs** | **switch errors** | **hamming errors** | **Raw span (bp)** | **Corrected span (bp)** |
| --- | --- | --- | --- | --- | --- | --- | --- | --- | --- |
| LongPhase | CycloneSEQ | minimap2 | 10 | 1888091 | 1882318 | 619 | 65592 | 2223387602 | 2223387602 |
| LongPhase | CycloneSEQ | minimap2 | 30 | 1895474 | 1893184 | 217 | 64497 | 2393836005 | 2393836005 |
| LongPhase | CycloneSEQ | minimap2 | 50 | 1894275 | 1892709 | 150 | 55039 | 2440017020 | 2440017020 |
| LongPhase | CycloneSEQ | winnowmap | 10 | 1887483 | 1881842 | 673 | 78717 | 2226826168 | 2226826168 |
| LongPhase | CycloneSEQ | winnowmap | 30 | 1893663 | 1891393 | 227 | 60298 | 2394954808 | 2394954808 |
| LongPhase | CycloneSEQ | winnowmap | 50 | 1891487 | 1889906 | 176 | 76079 | 2437830774 | 2437830774 |
| LongPhase | ONT | minimap2 | 10 | 1895667 | 1890517 | 1235 | 114044 | 2243954482 | 2243954482 |
| LongPhase | ONT | minimap2 | 30 | 1898974 | 1895205 | 163 | 27184 | 2297426824 | 2297426824 |
| LongPhase | ONT | minimap2 | 50 | 1898456 | 1895203 | 140 | 23826 | 2323694972 | 2323694972 |
| LongPhase | ONT | winnowmap | 10 | 1895211 | 1890099 | 1277 | 128092 | 2247171230 | 2247171230 |
| LongPhase | ONT | winnowmap | 30 | 1897767 | 1894001 | 189 | 27955 | 2298295363 | 2298295363 |
| LongPhase | ONT | winnowmap | 50 | 1896034 | 1892804 | 150 | 23532 | 2325652884 | 2325652884 |
| LongPhase | HiFi | minimap2 | 10 | 1899770 | 1885603 | 225 | 8619 | 1900072324 | 1900072324 |
| LongPhase | HiFi | minimap2 | 30 | 1900756 | 1891123 | 136 | 8552 | 2027264296 | 2027264296 |
| LongPhase | HiFi | minimap2 | 50 | 1900492 | 1891802 | 138 | 10790 | 2063380467 | 2063380467 |
| LongPhase | HiFi | winnowmap | 10 | 1898646 | 1884610 | 254 | 9942 | 1901842361 | 1901842361 |
| LongPhase | HiFi | winnowmap | 30 | 1899204 | 1889525 | 174 | 10572 | 2025232109 | 2025232109 |
| LongPhase | HiFi | winnowmap | 50 | 1898408 | 1889673 | 175 | 12088 | 2061357391 | 2061357391 |
| WhatsHap | CycloneSEQ | minimap2 | 10 | 1904866 | 1900071 | 1533 | 134947 | 2291179890 | 2291179890 |
| WhatsHap | CycloneSEQ | minimap2 | 30 | 1905350 | 1903637 | 522 | 142436 | 2443576090 | 2443576090 |
| WhatsHap | CycloneSEQ | minimap2 | 50 | 1905395 | 1904281 | 462 | 157007 | 2481953093 | 2481953093 |
| WhatsHap | CycloneSEQ | winnowmap | 10 | 1904870 | 1900181 | 1612 | 138228 | 2293622115 | 2293622115 |
| WhatsHap | CycloneSEQ | winnowmap | 30 | 1905343 | 1903642 | 538 | 139859 | 2443000110 | 2443000110 |
| WhatsHap | CycloneSEQ | winnowmap | 50 | 1905392 | 1904274 | 482 | 181613 | 2480576275 | 2480576275 |
| WhatsHap | ONT | minimap2 | 10 | 1905195 | 1903498 | 3976 | 424768 | 2479832764 | 2479832764 |
| WhatsHap | ONT | minimap2 | 30 | 1905294 | 1902917 | 891 | 144568 | 2403437243 | 2403437243 |
| WhatsHap | ONT | minimap2 | 50 | 1905321 | 1903183 | 632 | 112459 | 2411746181 | 2411746181 |
| WhatsHap | ONT | winnowmap | 10 | 1905243 | 1903557 | 4097 | 423388 | 2480269331 | 2480269331 |
| WhatsHap | ONT | winnowmap | 30 | 1905294 | 1902898 | 865 | 150337 | 2403506482 | 2403506482 |
| WhatsHap | ONT | winnowmap | 50 | 1905326 | 1903189 | 641 | 131680 | 2412148234 | 2412148234 |
| WhatsHap | HiFi | minimap2 | 10 | 1902294 | 1889681 | 806 | 28079 | 1963679283 | 1963679283 |
| WhatsHap | HiFi | minimap2 | 30 | 1903809 | 1895933 | 742 | 30849 | 2113696629 | 2113696629 |
| WhatsHap | HiFi | minimap2 | 50 | 1904175 | 1897369 | 732 | 42960 | 2158431965 | 2158431965 |
| WhatsHap | HiFi | winnowmap | 10 | 1902339 | 1889868 | 956 | 33495 | 1967213581 | 1967213581 |
| WhatsHap | HiFi | winnowmap | 30 | 1903813 | 1895999 | 845 | 43277 | 2116365562 | 2116365562 |
| WhatsHap | HiFi | winnowmap | 50 | 1904201 | 1897450 | 825 | 53988 | 2161341110 | 2161341110 |

Supplementary Table 16. SV cophasing denominators

| **Platform** | **Aligner** | **Depth (×)** | **Output het. SVs** | **Output phased het. SVs** | **Output phased (%)** | **Input het. SVs** | **Input het. phased** | **Input het. phased (%)** | **GT changes** |
| --- | --- | --- | --- | --- | --- | --- | --- | --- | --- |
| CycloneSEQ | minimap2 | 10 | 13399 | 9510 | 70.975446 | 13398 | 9509 | 70.97328 | 1 |
| CycloneSEQ | minimap2 | 30 | 16575 | 11853 | 71.511312 | 16571 | 11849 | 71.504435 | 4 |
| CycloneSEQ | minimap2 | 50 | 16506 | 11807 | 71.531564 | 16505 | 11806 | 71.529839 | 1 |
| CycloneSEQ | winnowmap | 10 | 14145 | 9336 | 66.002121 | 14144 | 9335 | 65.999717 | 1 |
| CycloneSEQ | winnowmap | 30 | 18351 | 12054 | 65.685794 | 18350 | 12053 | 65.683924 | 1 |
| CycloneSEQ | winnowmap | 50 | 18800 | 12248 | 65.148936 | 18800 | 12248 | 65.148936 | 0 |
| ONT | minimap2 | 10 | 13910 | 10032 | 72.120776 | 13907 | 10029 | 72.114762 | 3 |
| ONT | minimap2 | 30 | 17497 | 12059 | 68.920386 | 17492 | 12054 | 68.911502 | 5 |
| ONT | minimap2 | 50 | 17580 | 11741 | 66.786121 | 17576 | 11737 | 66.778562 | 4 |
| ONT | winnowmap | 10 | 14546 | 9861 | 67.791833 | 14546 | 9861 | 67.791833 | 0 |
| ONT | winnowmap | 30 | 19226 | 12269 | 63.814626 | 19225 | 12268 | 63.812744 | 1 |
| ONT | winnowmap | 50 | 19825 | 12023 | 60.645649 | 19820 | 12018 | 60.635721 | 5 |
| HiFi | minimap2 | 10 | 12461 | 9771 | 78.412647 | 12460 | 9770 | 78.410915 | 1 |
| HiFi | minimap2 | 30 | 16620 | 12711 | 76.480144 | 16620 | 12711 | 76.480144 | 0 |
| HiFi | minimap2 | 50 | 16884 | 12780 | 75.692964 | 16881 | 12777 | 75.688644 | 3 |
| HiFi | winnowmap | 10 | 13127 | 9627 | 73.337396 | 13127 | 9627 | 73.337396 | 0 |
| HiFi | winnowmap | 30 | 18342 | 12792 | 69.741577 | 18340 | 12790 | 69.738277 | 2 |
| HiFi | winnowmap | 50 | 19040 | 12937 | 67.946429 | 19039 | 12936 | 67.944745 | 1 |

Supplementary Table 17. CycloneSEQ depth series

| **Depth (×)** | **SNV F1 (%)** | **INDEL F1 (%)** | **cuteSV F1 (%)** | **Sniffles2 F1 (%)** | **sawfish F1 (%)** | **SVDSS F1 (%)** |
| --- | --- | --- | --- | --- | --- | --- |
| 5 | 84.8618 | 36.6613 | 79.353221 | 63.253325 | 78.97881 | 74.841418 |
| 10 | 93.6124 | 49.8175 | 84.74 | 82.12 | 89.67 | 84.42 |
| 15 | 95.1039 | 54.8887 | 84.691069 | 86.205588 | 91.367227 | 87.192717 |
| 20 | 95.5349 | 57.665 | 85.997702 | 87.765995 | 92.149792 | 88.788356 |
| 25 | 95.7385 | 59.5893 | 87.521048 | 88.52749 | 92.57832 | 89.82576 |
| 30 | 95.8437 | 60.9183 | 87.66 | 89.19 | 92.52 | 90.3 |
| 35 | 95.9029 | 62.0098 | 88.766121 | 89.476147 | 92.534247 | 90.816513 |
| 40 | 95.9532 | 62.8811 | 89.296597 | 89.683387 | 92.366622 | 90.986705 |
| 45 | 95.9811 | 63.543 | 89.685581 | 89.592044 | 92.259156 | 91.17449 |
| 50 | 96.0164 | 64.1171 | 90.03 | 89.66 | 92.27 | 91.39 |
| 55 | 96.0379 | 64.5834 | 90.137141 | 89.839563 | 92.188773 | 91.278948 |
| 60 | 96.0525 | 64.9495 | 90.181301 | 89.645246 | NA | 91.427175 |
| 65 | 96.0668 | 65.2206 | 90.292853 | 89.764834 | 91.908849 | 91.547076 |
| 70 | 96.0794 | 65.4161 | 90.370257 | 89.744774 | 91.756208 | 91.499256 |
| 90 | 96.1036 | 65.6751 | 90.387279 | 89.646867 | 91.357175 | NA |

Supplementary Table 18. Marginal gain summary

| **from depth** | **to depth** | **SNV gain (pp/5×)** | **INDEL gain (pp/5×)** | **sv available callers** | **SV median gain (pp/5×)** | **SV min gain (pp/5×)** | **SV max gain (pp/5×)** |
| --- | --- | --- | --- | --- | --- | --- | --- |
| 10 | 15 | 1.4915 | 5.0712 | 4 | 2.234972 | -0.048931 | 4.085588 |
| 15 | 20 | 0.431 | 2.7763 | 4 | 1.43352 | 0.782564 | 1.595639 |
| 20 | 25 | 0.2036 | 1.9243 | 4 | 0.899449 | 0.428528 | 1.523347 |
| 25 | 30 | 0.1052 | 1.329 | 4 | 0.306596 | -0.05832 | 0.66251 |
| 30 | 35 | 0.0592 | 1.0915 | 4 | 0.40133 | 0.014247 | 1.106121 |
| 35 | 40 | 0.0503 | 0.8713 | 4 | 0.188715 | -0.167626 | 0.530476 |
| 40 | 45 | 0.0279 | 0.6619 | 4 | 0.048222 | -0.107465 | 0.388985 |
| 45 | 50 | 0.0353 | 0.5741 | 4 | 0.141733 | 0.010844 | 0.344419 |
| 50 | 55 | 0.0215 | 0.4663 | 4 | 0.012957 | -0.111052 | 0.179563 |
| 55 | 60 | 0.0146 | 0.3661 | 3 | NA | NA | NA |
| 60 | 65 | 0.0143 | 0.2711 | 3 | NA | NA | NA |
| 65 | 70 | 0.0126 | 0.1955 | 4 | -0.03394 | -0.152641 | 0.077403 |
| 70 | 90 | 0.00605 | 0.06475 | 3 | NA | NA | NA |

Supplementary Table 19. Candidate depth heatmap

| **Depth (×)** | **SNV loss (pp)** | **INDEL loss (pp)** | **cuteSV loss (pp)** | **Sniffles2 loss (pp)** | **sawfish loss (pp)** | **SVDSS loss (pp)** |
| --- | --- | --- | --- | --- | --- | --- |
| 35 | 0.2007 | 3.6653 | 1.621158 | 0.363416 | 0.044072 | 0.730563 |
| 40 | 0.1504 | 2.794 | 1.090682 | 0.156176 | 0.211698 | 0.560372 |
| 45 | 0.1225 | 2.1321 | 0.701697 | 0.247519 | 0.319164 | 0.372586 |
| 50 | 0.0872 | 1.558 | 0.357279 | 0.179563 | 0.30832 | 0.157076 |
| 55 | 0.0657 | 1.0917 | 0.250138 | 0 | 0.389546 | 0.268129 |
| 65 | 0.0368 | 0.4545 | 0.094425 | 0.074728 | 0.669471 | 0 |
| 70 | 0.0242 | 0.259 | 0.017022 | 0.094788 | 0.822112 | 0.047821 |

Supplementary Table 20. cuteSV 50x parameter contrasts

| **panel** | **run id** | **support** | **mapq** | **ins bias** | **ins ratio** | **del bias** | **del ratio** | **raw f1** | **refined f1** | **raw delta (pp)** | **refined delta (pp)** |
| --- | --- | --- | --- | --- | --- | --- | --- | --- | --- | --- | --- |
| e | R2_01_baseline_s5_q20 | 5 | 20 | 100 | 0.3 | 100 | 0.3 | 0.8153 | 0.9063 | 0 | 0 |
| e | R2_02_support_s3_q20 | 3 | 20 | 100 | 0.3 | 100 | 0.3 | 0.8179 | 0.91 | 0.26 | 0.37 |
| e | R2_03_support_s4_q20 | 4 | 20 | 100 | 0.3 | 100 | 0.3 | 0.8168 | 0.9087 | 0.15 | 0.24 |
| e | R2_04_support_s6_q20 | 6 | 20 | 100 | 0.3 | 100 | 0.3 | 0.8146 | 0.9052 | -0.07 | -0.11 |
| e | R2_05_support_s8_q20 | 8 | 20 | 100 | 0.3 | 100 | 0.3 | 0.8125 | 0.9033 | -0.28 | -0.3 |
| f | R2_06_bias_50_50_q20 | 5 | 20 | 50 | 0.3 | 50 | 0.3 | 0.8126 | 0.9016 | -0.27 | -0.47 |
| f | R2_07_bias_200_200_q20 | 5 | 20 | 200 | 0.3 | 200 | 0.3 | 0.809 | 0.9022 | -0.63 | -0.41 |
| f | R2_08_ratio_0p2_0p2_q20 | 5 | 20 | 100 | 0.2 | 100 | 0.2 | 0.8154 | 0.9058 | 0.01 | -0.05 |
| f | R2_09_ratio_0p4_0p4_q20 | 5 | 20 | 100 | 0.4 | 100 | 0.4 | 0.8114 | 0.9032 | -0.39 | -0.31 |
| f | R2_10_asym_INS50_DEL100_q20 | 5 | 20 | 50 | 0.3 | 100 | 0.3 | 0.814 | 0.9035 | -0.13 | -0.28 |
| f | R2_11_asym_INS100_DEL50_q20 | 5 | 20 | 100 | 0.3 | 50 | 0.3 | 0.8139 | 0.9039 | -0.14 | -0.24 |
| f | R2_12_asym_INS200_DEL100_q20 | 5 | 20 | 200 | 0.3 | 100 | 0.3 | 0.8121 | 0.9038 | -0.32 | -0.25 |
| f | R2_13_asym_INS100_DEL200_q20 | 5 | 20 | 100 | 0.3 | 200 | 0.3 | 0.8123 | 0.904 | -0.3 | -0.23 |
| f | R2_14_mapq_s5_q10 | 5 | 10 | 100 | 0.3 | 100 | 0.3 | 0.816 | 0.9067 | 0.07 | 0.04 |

Supplementary Table 21. Sniffles2 parameter tuning and paired MAPQ comparisons.

Full data for Supplementary Table 21, including the Sniffles2 parameter grid and paired MAPQ comparisons, are provided in Additional file 2, worksheet "Table 21".

### Supplementary Methods and reproducibility tables

The main manuscript Methods describe the complete analysis. The tables below document actual read inputs, verified software versions and public input resources. Analytical conditions derive from one reference individual and are not independent biological replicates. The SNP phasing comparison uses a fixed candidate-marker intersection, with condition-specific assessed-marker and pair counts; SV co-phasing uses output heterozygous GT records as its denominator.

#### Supplementary Table 22. Actual read subsets

| **Platform** | **Nominal depth (×)** | **Reads** | **Bases** | **Achieved depth (×)** | **Mean length (bp)** | **Read N50 (bp)** |
| --- | --- | --- | --- | --- | --- | --- |
| CycloneSEQ | 10 | 1986304 | 32163147689 | 9.996792 | 16192.5 | 25958.0 |
| CycloneSEQ | 30 | 5958447 | 96485205146 | 29.989059 | 16193.0 | 25954.0 |
| CycloneSEQ | 50 | 9927430 | 160796842909 | 49.978087 | 16197.2 | 25961.0 |
| ONT | 10 | 1746671 | 32180794830 | 10.002277 | 18424.1 | 29405.0 |
| ONT | 30 | 5241466 | 96535332324 | 30.004639 | 18417.6 | 29397.0 |
| ONT | 50 | 8346242 | 153684735368 | 47.767536 | 18413.6 | 29395.0 |
| PacBio HiFi | 10 | 2296487 | 32180838832 | 10.002291 | 14013.1 | 16767.0 |
| PacBio HiFi | 30 | 6886760 | 96528964258 | 30.00266 | 14016.6 | 16771.0 |
| PacBio HiFi | 50 | 11475915 | 160845333456 | 49.993158 | 14015.9 | 16771.0 |

#### Supplementary Table 23. Verified software versions

| **Software/model** | **Version/identifier** |
| --- | --- |
| CycloneSEQ run software | V1.3.1.14 |
| CycloneSEQ basecall model | G400-ER_DNA_S1_basic_0.9.6 |
| ONT basecall model | dna_r10.4.1_e8.2_400bps_sup@v5.0.0 |
| PacBio CCS | 8.2.0 |
| NanoPlot | 1.47.0 |
| minimap2 | 2.30-r1287 |
| Winnowmap | 2.03 |
| meryl | 1.4.1 |
| samtools | 1.23.1 |
| samtools, remote mosaic environment | 1.23 |
| Clair3, main small-variant and depth analyses | 1.0.4 |
| Clair3, final phasing inputs | 1.0.4 |
| WhatsHap, internal Clair3 1.0.4 dependency | 1.7 |
| hap.py | 0.3.15 |
| RTG Tools | 3.13 |
| bcftools, hap.py preprocessing | 1.17 |
| bcftools, SV/phasing utility environment | 1.23.1 |
| cuteSV | 2.1.3 |
| Sniffles2 | 2.7.1 |
| sawfish | 2.2.1 |
| SVDSS | 2.1.0 |
| kanpig | 2.0.2 |
| Truvari | 5.1.1 |
| MAFFT | 7.526 |
| TRGT | 5.1.0-ec66463 |
| xTea long-read branch | xTea_long_release_v0.1.0; 2d4cc7d80b6f5725248a458c77cae5f3446dfa64 |
| LongPhase | 2.0.2 |
| WhatsHap, phasing/comparison | 2.8 |

#### Supplementary Table 24. Data and reference resources

| **Resource** | **Identifier** | **Public location / archive status** |
| --- | --- | --- |
| CycloneSEQ | CNP0010497; CNS1627232; CNX1434007; CNR1668107–CNR1668140 | https://doi.org/10.26036/CNP0010497 |
| ONT | giab_2025.01/HG002/PAW70337 | https://ont-open-data.s3.amazonaws.com/giab_2025.01/basecalling/sup/HG002/PAW70337/calls.sorted.bam |
| HiFi rep1 | Revio 2024Q4 HG002_rep1 | https://downloads.pacbcloud.com/public/revio/2024Q4/WGS/GIAB_trio/HG002_rep1/analysis/GRCh38.m84039_241001_220042_s2.hifi_reads.bc2018.bam |
| HiFi rep2 | Revio 2024Q4 HG002_rep2 | https://downloads.pacbcloud.com/public/revio/2024Q4/WGS/GIAB_trio/HG002_rep2/analysis/GRCh38.m84039_241002_040926_s1.hifi_reads.bc2024.bam |
| Small-variant truth | GIAB v5.0q HG002 GRCh38 | https://ftp.ncbi.nlm.nih.gov/ReferenceSamples/giab/release/AshkenazimTrio/HG002_NA24385_son/v5.0q/ |
| Whole-genome SV truth | GIAB HG002 v5.0q GRCh38 structural-variant benchmark | https://ftp.ncbi.nlm.nih.gov/ReferenceSamples/giab/release/AshkenazimTrio/HG002_NA24385_son/v5.0q/ |
| CMRG SV truth | v0.01 | https://ftp.ncbi.nlm.nih.gov/giab/ftp/data/AshkenazimTrio/analysis/NIST_HG002_medical_genes_SV_benchmark_v0.01/ |
| Personalized reference | HG002 v1.2 | https://s3-us-west-2.amazonaws.com/human-pangenomics/T2T/HG002/assemblies/hg002v1.2.fasta.gz |
| Personalized reference resources | HG002 v1.2 exclusions and heterozygous alleles | https://s3-us-west-2.amazonaws.com/human-pangenomics/T2T/HG002/assemblies/polishing/HG002/v1.2/benchmark/resources/hg002v1.2.resources.tar.gz |
| STR catalog | 171,146 polymorphic loci on GRCh38 | Zenodo, version 0.0.2; file: polymorphic_repeats.hg38.bed; https://doi.org/10.5281/zenodo.8329210 |
| ONT Clair3 R1041 model | r1041_e82_400bps_sup_v500 | https://cdn.oxfordnanoportal.com/software/analysis/models/clair3/r1041_e82_400bps_sup_v500.tar.gz |
| xTea repeat resources | Archived rep_lib_annotation and consensus_mask_lrd | https://github.com/parklab/xTea/tree/xTea_long_release_v0.1.0 |

### Supplementary figure source tables

Supplementary Table 25. Alignment and reference sensitivity source data.

Source data for Supplementary Figure S1. Parts a and b contain GRCh38 breadth and primary mapping data for minimap2 and Winnowmap (18 rows each); parts c and d contain HG002 v1.2 reliable nuclear breadth and primary mapping data for minimap2 (9 rows each). Original reference denominators, mapped-read counts and input-read counts are retained. GRCh38 and HG002 v1.2 coverage use different reference scopes and filters. Full data are provided in Additional file 2, worksheet "Table 25" (parts a–d).

Supplementary Table 26. Winnowmap structural variant benchmarking source data.

Source data for Supplementary Figure S2. Part a contains 108 caller-level precision, recall and F1 observations across three platforms, three depths, four callers and three plotted benchmark/evaluation combinations: whole-genome GIAB v5.0q raw/refined and regional CMRG SV v0.01 raw. The 36 rows at 30× also provide the precision–recall panels. Part b provides 27 box summaries using four caller observations per group. F1, precision and recall are fractions (0–1); caller comparisons are not biological replicates. Full data are provided in Additional file 2, worksheet "Table 26" (parts a–b).

Supplementary Table 27. Caller-specific structural variant depth-response source data.

Source data for Supplementary Figure S4. Part a contains 60 caller–depth positions (58 observed results), retaining missing sawfish 60× and SVDSS 90× results without imputation; precision, recall and refined F1 are percentages (0–100). Part b contains 56 adjacent-depth positions, with changes normalized to pp per 5× and unavailable endpoints retained. Part c records the independent 0.005-F1 (0.5-pp) tolerance, each caller’s observed maximum, selected depth and precision/recall/F1 at the selected point. Selected depths are 20× for sawfish, 35× for Sniffles2, 45× for SVDSS and 50× for cuteSV. This caller-specific rule differs from the joint criteria in Main Figure 6. Full data are provided in Additional file 2, worksheet "Table 27" (parts a–c).
